# Methylated Nucleotide Sensing Activates the Type I Metis Antiphage System through Supramolecular Assembly

**DOI:** 10.64898/2026.12.24.775377

**Authors:** Kun Pang, Haoran Wang, Jiaxuan Yang, Guanyu Chen, Ying Zhao, Xiangchao Liu, Jialu Li, Xuelan Li, Xuping Shentu, Zihong Ye, Xiaoping Yu, Zhubing Shi

**Author notes:** (X.Y.); (Z.S.). These authors contributed equally (Kun Pang, Haoran Wang).

## Abstract

Bacteria employ diverse immune systems to defend against bacteriophage infection, many of which eliminate infected cells by depleting the essential metabolite nicotinamide adenine dinucleotide (NAD^+^)^1-5^. How infection-derived signals activate these self-toxic effectors remains largely unknown. The recently characterized type I Metis system employs a noncanonical NAD^+^ hydrolase MisA to mediate antiphage defense following activation by *N*^6^-methyl-deoxyadenosine monophosphate (m^6^dAMP), a modified nucleotide generated during phage infection^6^. Here, we determined the cryo-electron microscopy (cryo-EM) structures of MisA in multiple functional states, revealing a hierarchical activation mechanism. The binding of m^6^dAMP to the N-terminal PUA-like nucleotide-binding domain (PLD) induces extensive conformational remodeling that drives the cooperative assembly of MisA hexamers into a filament. Filament formation allosterically reorganizes the C-terminal catalytic calcineurin-like phosphoesterase domain (CLPD) to create a competent NAD^+^-binding site, whereas subsequent substrate binding stabilizes the active conformation through local structural rearrangement. Structure-guided mutagenesis demonstrates that both ligand-induced conformational changes and filament assembly are essential for MisA activation. Together, our findings reveal a novel mechanism of bacterial immunity by which a phage infection-derived modified nucleotide activates an antiviral NAD^+^ phosphoesterase through long-range allosteric regulation and supramolecular assembly.

## Main

Bacteria are engaged in a continuous evolutionary arms race with bacteriophages and have evolved diverse antiphage defense systems, including restriction-modification, CRISPR-Cas and abortive infection systems^1–5^. Recent genomics and functional screens have expanded this repertoire, uncovering defense systems that deploy diverse strategies, including NAD^+^ depletion, cyclic nucleotide signaling, nucleic acid degradation, and membrane disruption^7–13^. Among them, NAD^+^ depletion has emerged as a widespread antiviral strategy: at least 7% of sequenced bacterial genomes encode antiphage systems predicted to trigger NAD^+^ depletion upon phage infection^14^. Several such defense systems, including CBASS^10^, Thoeris^8^, Pycsar^15^, DSR2^16^, and SPARTA^17^, activate TIR and SIR2 family NADases that hydrolyze NAD^+^ and thereby compromise essential cellular processes^16,18,19^. However, how infection-associated signals are coupled to activation of NAD^+^-degrading effectors remains incompletely understood.

The recently identified type I Metis defense system employs a distinct mechanism of NAD^+^ depletion^6,20^. In *Escherichia coli* (*E. coli*) 401675, its effector protein MisA cleaves NAD^+^ into nicotinamide mononucleotide (NMN) and adenosine monophosphate (AMP)^6^, rather than the nicotinamide (NAM) and ADP-ribose (ADPR) or related derivatives generated by known antiphage NADases. MisA is activated by m^6^dAMP, a modified nucleotide generated through degradation of methylated host genomic DNA by a phage-encoded endonuclease, whereas MisB, located in the same operon, degrades basal levels of m^6^dAMP to prevent toxicity. MisA comprises an N-terminal pseudouridine synthase and archaeosine transglycosylase (PUA)-like domain (PLD) and a C-terminal calcineurin-like phosphoesterase domain (CLPD), which recognizes m^6^dAMP and catalyzes NAD^+^ hydrolysis, respectively. However, how ligand recognition by the PLD is coupled to the activation of the distal catalytic CLPD remains unknown. During the preparation of our manuscript, Zhang *et al*. reported the Metis antiphage system from *E. coli* ECOR28, in which the MisA homolog PUA-Calcineurin-CE (PUA-Cal) functions as a dADP hydrolase but not as a NAD^+^ hydrolase^21^. Upon phage infection, PUA-Cal, present as a hexamer in the resting state, is activated by m^6^dAMP to assemble an active filament, which converts dADP to dAMP. However, why MisA homologs in two *E. coli* strains defend against phage infection through distinct mechanisms remains unknown.

Here, we combine biochemical and cryo-EM analyses to capture MisA from *E. coli* 401675 in multiple functional states along its activation pathway. Our structures reveal that m^6^dAMP binding drives hierarchical conformational rearrangements and cooperative filament assembly, which allosterically remodels the CLPD to enable NAD^+^ binding and hydrolysis. Structure-based mutagenesis validates the critical roles of key intra- and intermolecular interfaces and conformational transitions in MisA filament assembly and activation. These findings reveal the molecular mechanism by which a modified nucleotide is sensed and converted into activation of an antiviral phosphoesterase that consumes cellular NAD^+^ to abort infection.

### Biochemical characterization of MisA

We expressed and purified recombinant *E. coli* MisA and its catalytically inactive N288A mutant for biochemical and structural characterization. During size-exclusion chromatography, MisA was eluted at an apparent molecular weight (MW) substantially larger than that of the monomeric MisA, suggesting it forms an oligomer in solution (Extended Data Fig. 1a and 1b). To determine its oligomeric state, we used mass photometry to measure the MW of the purified MisA sample. Mass photometry revealed two predominant populations corresponding to monomeric and hexameric MisA (53 kDa and 377 kDa, respectively) (Extended Data Fig. 1c). The existence of the monomeric peak likely arises from partial dissociation of MisA hexamer under the low concentration condition required for mass photometry analysis.

**Fig. 1.**
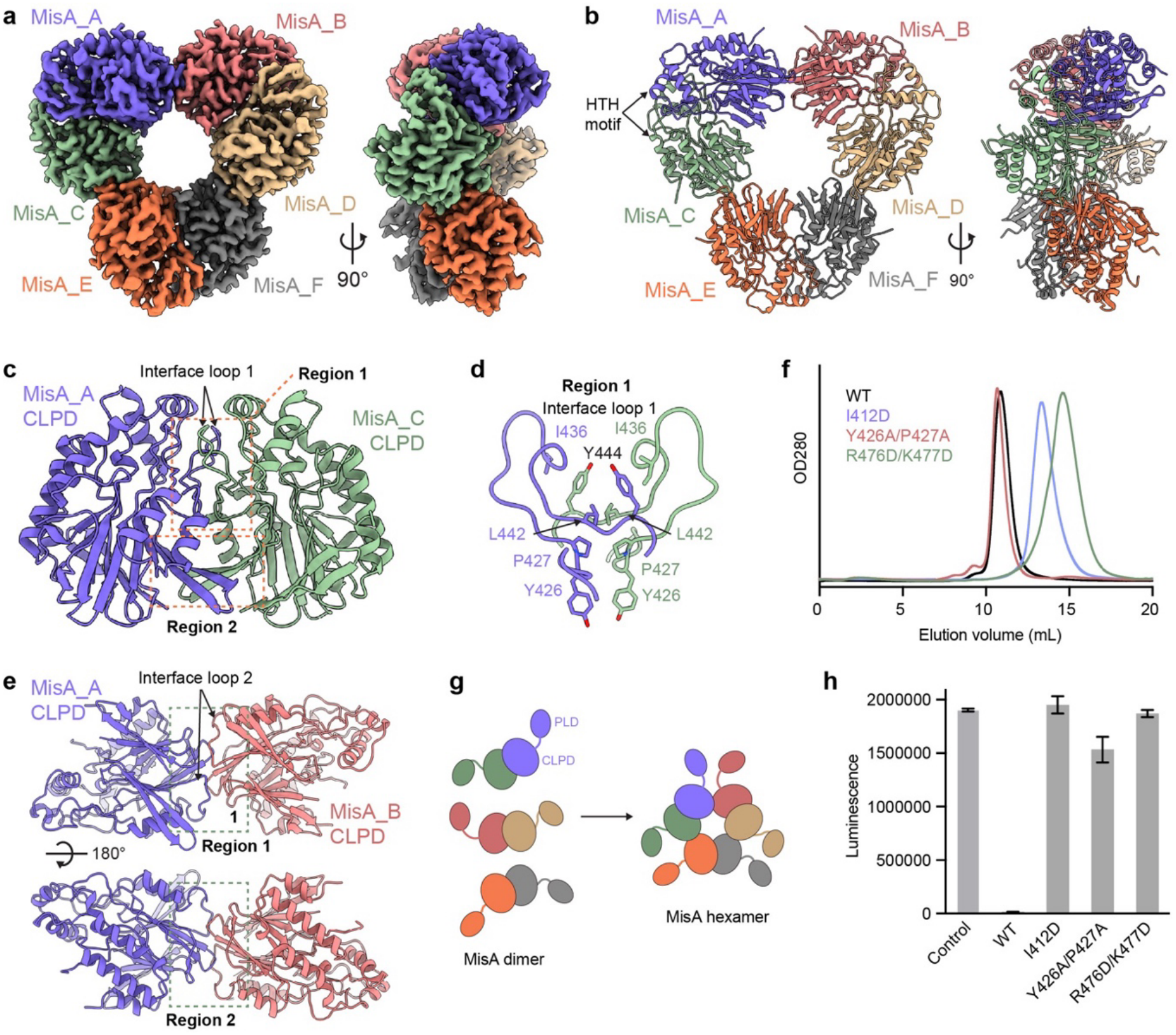
Cryo-EM structure of apo MisA hexamer. **a**, Cryo-EM density map of the apo MisA hexamer shown in top and side views. Densities of individual MisA protomers are colored separately. **b**, Cartoon representation of the apo MisA hexamer structure. The six protomers are labeled MisA_A to MisA_F. The helix-turn-helix (HTH) motifs from MisA_A/C are indicated. **c**, Structure of a CLPD dimer from MisA_A and MisA_C. Two regions of this dimerization interface are indicated. **d**, Close-up view of MisA_A/C CLPD interface region 1, involving interface loop 1. **e**, Dimerization of two adjacent CLPD dimers through MisA_A and MisA_B, mediating assembly of the trimer-of-dimers hexamer. **f**, Size-exclusion chromatography of wild-type MisA and the indicated interface mutants. **g**, Schematic model illustrating assembly of the MisA hexamer from dimers. **h**, NAD^+^-degrading activities of wild-type MisA and the indicated interface mutants. Data are presented as mean ± SD from three independent measurements.

Consistent with the previous report^6^, MisA exhibited NAD^+^-degrading activity only in the presence of m^6^dAMP (Extended Data Fig. 1d). Mn^2+^, Mg^2+^, and Fe^3+^ each supported NAD^+^ degradation by MisA, whereas Zn^2+^ did not (Extended Data Fig. 1e). High-performance liquid chromatography analysis further confirmed that NMN and AMP are the products of NAD^+^ consumption by MisA (Extended Data Fig. 1f).

Next, we examined the assembly of MisA by negative stain EM. Purified MisA predominantly forms hollow ring-shaped particles (Extended Data Fig. 1g). Upon the addition of m^6^dAMP, MisA rings further assembled into extended filamentous structures, indicating that m^6^dAMP activates MisA by driving its supramolecular assembly.

### Structure of apo MisA hexamer

To elucidate the structural basis of MisA assembly, we performed single-particle cryo-EM analysis. The MisA sample exhibited substantial oligomeric and conformational heterogeneity, yielding reconstructions of one dimer and two hexamers at overall resolutions of 3.9 Å, 3.4 Å and 3.6 Å, respectively (Extended Data Fig. 2 and Table 1). The two MisA hexamers adopt nearly identical CLPD conformations, although only one contained additional density for two of the six PLDs (Extended Data Fig. 3a). Map comparison of the dimer and hexamer indicated that the dimer is the basic assembly unit of the hexamer (Extended Data Fig. 3b). We thereby focused on the hexameric structures for subsequent analysis.

MisA forms a non-planar, ring-shaped hexamer with an outer diameter of ∼150 Å and a central pore of ∼35 Å (Fig. 1a,b). For clarity, the six protomers in MisA hexamer are designated MisA_A to MisA_F. The CLPDs assemble as a trimer of dimers with overall D3 symmetry, forming a three-lobed propeller architecture (Fig. 1b). Each CLPD adopts a β-sandwich fold flanked by seven α helices (α5– 11), with a helix-turn-helix (HTH) motif formed between the α7 and α8 helices (Extended Data Fig. 4). Thirteen β strands fold to two layers of β sheets—six-stranded terminal and seven-stranded central β sheets. The terminal β sheet consists of three N-terminal strands (β9–11) and four C-terminal strands (β18–20), while the central β sheet is formed by β8 and β12–17 strands.

The MisA hexamer is assembled hierarchically through two distinct CLPD interfaces. Within each dimer (e.g., MisA_A and MisA_C), the β16 strands of the central β sheets from two protomers form an anti-parallel intermolecular β sheet, generating a continuous 14-stranded β sheet, which together with the β14/α11 loop (hereafter termed interface loop 1), constitutes the main dimerization interface (Fig. 1c,d and Extended Data Fig. 3c). Three such dimers subsequently associate to form the hexamer through a second interface involving the β12/β13 and β18/β19 strand regions and the α10/β14 loop (designated interface loop 2) (Fig. 1e and Extended Data Fig. 3d,e). Both CLPD interfaces are stabilized by hydrophobic and hydrogen-bonding interactions.

To evaluate the functional importance of two MisA CLPD interfaces, we mutated several key residues to disrupt either dimer or hexamer formation. Mutation of R476D/K477D, designed to destabilize the intermolecular β sheet within the CLPD dimer unit, converted MisA from a hexamer to a monomer (Fig. 1f). In contrast, mutating I412, which is located at the interface between neighboring dimers, only converted the hexamer into a dimer. These results further support that the MisA hexamer is assembled via dimerization followed by trimerization of dimers (Fig. 1g). Both interface-disrupting mutants abolished the NAD^+^-degrading activity of MisA (Fig. 1h). Notably, the interface loop 1 mutation Y426A/P427A impaired catalysis without disrupting oligomerization (Fig. 1f,h), indicating that this loop mainly contributes to the catalytic function of MisA (see below). Together, these findings establish a hierarchical CLPD assembly mechanism that is essential for MisA activation.

### Structure of MisA hexamer bound with endogenous m^6^dAMP

In another structure of MisA hexamer, PLDs were resolved only in MisA_A and MisA_B protomers, whereas the remaining four PLDs were invisible, reflecting the dynamic PLD–CLPD interaction (Fig. 2a,b). An extra density was detected exclusively on the PLD of MisA_A (Fig. 2c,d). We performed liquid chromatography–tandem mass spectrometry (LC–MS/MS) to identify this small molecule as endogenous m^6^dAMP (Extended Data Fig. 3f), and thus this structure likely captures a ligand-bound intermediate state. The PLD adopts a compact β-barrel fold with seven β strands (β1–7) and four α helices (α1–4) (Fig. 2d). The PLD β-barrel is capped by α1 and α2 helices. The PLD recognizes m^6^dAMP through an aromatic cage (Fig. 2e). The base of m^6^dAMP is stabilized by π-π stacking with residue W39, as well as extensive hydrophobic and hydrogen-bonding interactions, while its phosphate group of m^6^dAMP is positioned by positively charged and polar residues from the PLD and adjacent CLPD (Fig. 2f). These m^6^dAMP-binding residues are conserved across species (Extended Data Fig. 4). Consistent with our observation, the mutations R9E and W39A impaired NAD^+^ consumption and antiphage activity, as shown in a recent study^6^.

**Fig. 2.**
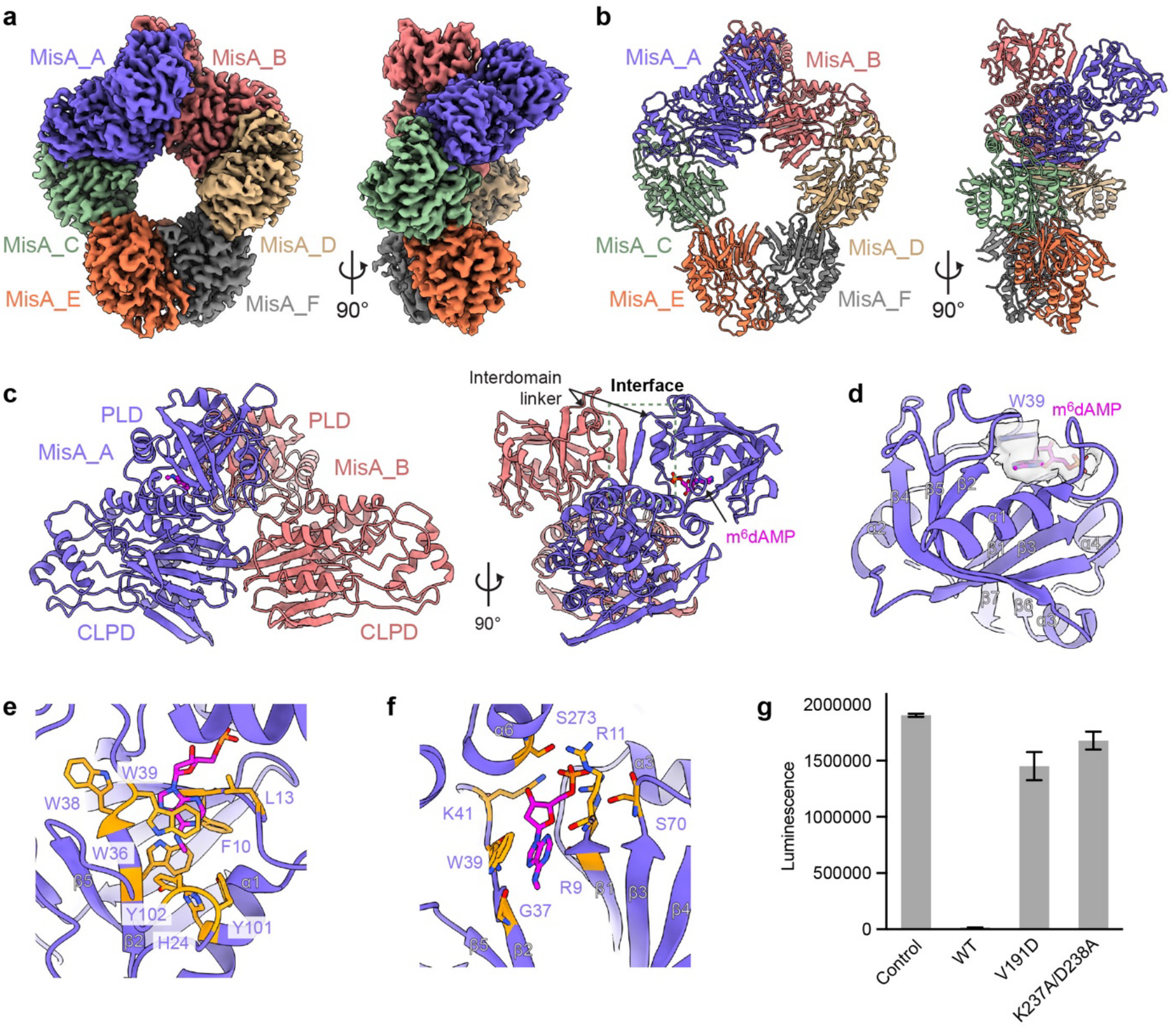
Cryo-EM structure of m^6^dAMP-bound MisA hexamer. **a**, Cryo-EM density map of the m^6^dAMP-bound MisA hexamer shown in top and side views. Densities of individual MisA protomers are colored separately. **b**, Cartoon representation of the m^6^dAMP-bound MisA hexamer. Only the PLDs of protomers MisA_A and MisA_B are resolved, whereas the remaining four PLDs are invisible. **c**, Overall structure of the MisA_A/B dimer. **d**, Density of m^6^dAMP in the MisA_A PLD. **e**, Close-up view of the m^6^dAMP-binding site of MisA_A PLD. m^6^dAMP inserts into the aromatic cage of PLD. **f**, Recognition of the phosphate group of m^6^dAMP by the PLD and CLPD. **g**, NAD^+^-degrading activities of wild-type MisA and the indicated interface mutants. Data are presented as mean ± SD from three independent measurements.

The two resolved PLDs are connected through interdomain linkers, which fold into β’ strands and pair to constitute an intermolecular β sheet (Fig. 2c and Extended Data Fig. 3g). The segment following the β’ strand in the interdomain linker adopts distinct conformations in the two protomers (Extended Data Fig. 3h). The segment folds into a short helix (α’) in MisA_A, whereas it remains extended in MisA_B, resulting in an asymmetric interface. The PLDs also directly contact their cognate CLPDs through distinct interfaces. In MisA_A, the CLPD contacts residues near the m^6^dAMP-binding site, whereas MisA_B PLD engages the CLPD primarily through the β1/α1 loop (Extended Data Fig. 3i-k). Thus, m^6^dAMP binding is associated with asymmetric PLD–CLPD interactions within the hexamer.

Mutations predicted to disrupt the interdomain linker interface (V191D) or PLD–CLPD contacts (K237A/D238A) abrogated NAD^+^-degrading activity without altering MisA oligomerization (Fig. 2g and Extended Data Fig. 3l). These findings suggest that PLD–CLPD interactions contribute to ligand-dependent activation rather than hexamer formation, potentially stabilizing m^6^dAMP recognition and priming the conformational rearrangements required for subsequent filament assembly.

### Filament assembly and metal ion binding of m^6^dAMP-bound MisA

To determine how m^6^dAMP induces MisA filament assembly, we performed cryo-EM analysis of MisA incubated with m^6^dAMP. Consistent with the negative stain observations, MisA formed abundant filamentous assemblies on the cryo-EM grids (Extended Data Fig. 5). 3D reconstruction of the filament yielded a 3.13 Å map with well-resolved densities for both the PLD and CLPD (Extended Data Table 1).

MisA hexamers stack into a left-handed helical filament with a rise of ∼50 Å and a twist of ∼8.4° (Fig. 3a–c). The CLPD hexamers form the filament scaffold, while PLD dimers decorate its exterior. Compared with the isolated hexamer, the MisA filament preserves the central pore while increasing the overall diameter to ∼230 Å. The catalytic pocket of each CLPD contains two metal ions and a water molecule coordinated by the conserved residues D212, H214, D251, N288, H289, H422, H465, and H467 (Fig. 3d and Extended Data Fig. 4), closely resembling those of other calcineurin-like phosphoesterases^22^. In support of this structural observation, bacteria harboring MisA mutations, including D251A, N288A, H289A, and H467A, lost phage-defense activity^6^.

**Fig. 3.**
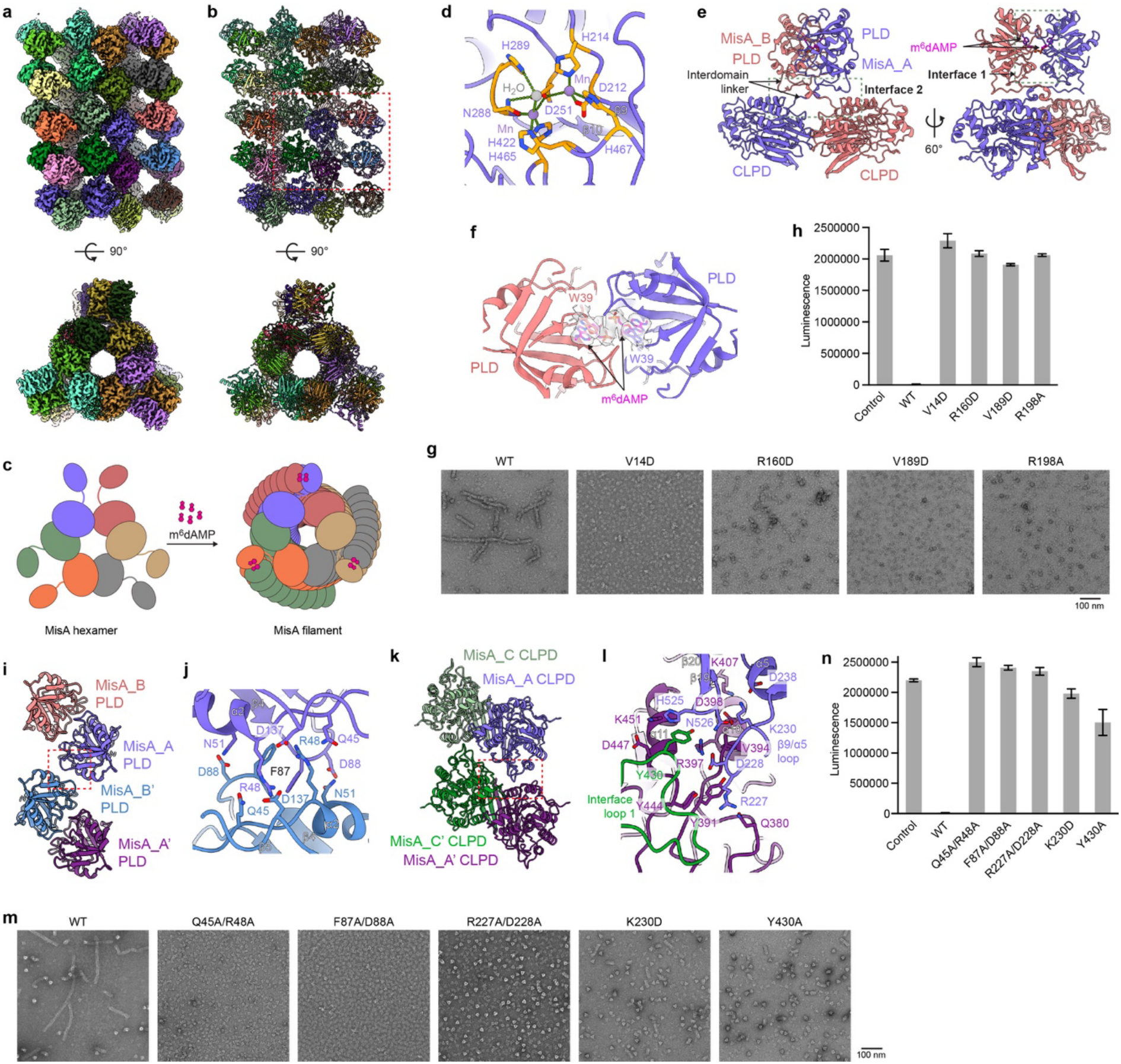
Cryo-EM structure of m^6^dAMP-bound MisA filament. **a**, Cryo-EM density map of the m^6^dAMP-bound MisA filament shown in side and top views. Densities of individual MisA protomers are colored separately to illustrate filament organization. **b**, Cartoon representation of the m^6^dAMP-bound MisA filament. MisA hexamers stack into a left-handed helical assembly. **c**, Cartoon model illustrating the assembly of the MisA hexamer to the filament upon m^6^dAMP binding. **d**, Close-up view of the catalytic center in the MisA CLPD. Two metal ions and one water molecule are coordinated by conserved residues. **e**, Overall structure of the MisA_A/B dimer in the filament. Interfaces 1 and 2 are indicated. **f**, Close-up view of the MisA_A/B PLD dimer. The m^6^dAMP-binding sites in MisA_A/B dimer are positioned face-to-face, and each ligand is coordinated by residues contributed from both protomers. Densities of m^6^dAMP and W39 are shown. **g**, Negative stain EM micrographs of wild-type MisA and the indicated interface mutants. **h**, NAD^+^-degrading activities of wild-type MisA and the indicated interface mutants. Data are presented as mean ± SD from three independent measurements. **i**, Overall structure of MisA_A/B/A’/B’ PLD tetramer. **j**, Detailed dimerization interface of MisA_A/B’ PLDs in the filament. **k**, Overall structure of MisA_A/C/A’/C’ CLPD tetramer. **l**, Detailed interface of MisA_A/C/A’/C’ CLPD tetramer in the filament. **m**, Negative stain EM micrographs of wild-type MisA and the indicated interface mutants. **n**, NAD^+^-degrading activities of wild-type MisA and the indicated interface mutants. Data are presented as mean ± SD from three independent measurements.

### Altered hexameric assembly in MisA filament

Filament formation of MisA is accompanied by a striking reorganization of the PLDs and the interdomain linker. Unlike the asymmetric PLD arrangement observed in the isolated hexamer, two interacting PLDs from adjacent MisA dimer units (MisA_A and MisA_B) adopt equivalent conformations and form a symmetric dimer in the filament (Fig. 3e). Each PLD binds one m^6^dAMP, positioning the two ligand-binding pockets in close proximity (Fig. 3f). Notably, each m^6^dAMP is recognized by residues from both PLDs (Extended Data Fig. 6a,b), indicating that ligand binding is coupled to PLD dimerization. The PLD dimer is stabilized by an extensive network of interactions, involving ion pairs, hydrogen bonds, and hydrophobic packing. Concomitant with PLD dimerization, the interdomain linkers undergo a dramatic conformational rearrangement. The linkers from two MisA protomers cross over to form a domain-swapped dimer that bridges the two PLDs and their associated CLPDs (Fig. 3e and Extended Data Fig. 6c). Together, these interactions generate a tightly associated PLD dimer and stable PLD–CLPD contacts that couples the ligand binding to the higher-order assembly of MisA.

Next, we introduced mutations to weaken these specific MisA interfaces in the filamentous state and examined the effects on its assembly and activity. Mutations at the PLD dimerization interface, including V14D and R160D, disrupted filament formation (Fig. 3g). Likewise, mutations at linker–linker and linker–CLPD interfaces, including V189D and R198A, failed to form filaments. All four MisA mutants also lost NAD^+^-degrading activity (Fig. 3h), indicating that m^6^dAMP-mediated PLD dimerization and linker-mediated domain swapping are both indispensable for MisA filament assembly and activation.

### Both PLD and CLPD mediate MisA filament assembly

The cryo-EM structure reveals that filament assembly of MisA is stabilized by cooperative inter-hexamer interactions mediated by both the PLD and CLPD. At the filament exterior, four PLDs from two neighboring MisA hexamers (MisA_A/B and MisA_A’/B’) form one assembly module (Fig. 3i). Only one pair of opposing PLDs (MisA_A and MisA_B’) directly contact, whereas the remaining two PLDs are positioned peripherally without forming direct contacts. The PLD interface is mediated primarily by the α2 helix together with the β4/β5 and β6/α4 loops (Fig. 3j). Specifically, residues R48 in the α2 helix and F87 in the β4/β5 loop engage in reciprocal π–π and cation–π interactions across the interface.

Within the filament core, the CLPDs establish a second layer of inter-hexamer contacts. All four CLPDs from two adjacent MisA hexamers (MisA_A/C and MisA_A’/C’) form another assembly unit (Fig. 3k). Among these, MisA_A simultaneously interacts with both MisA_A’ and MisA_C’. At the interface, the β9/α5 loop of MisA_A contacts the α10 helix and its flanking loops in MisA_A’ (Fig. 3l). MisA_C’ engages through residue Y430 in the interface loop 1, which is sandwiched between the β19/β20 loop of MisA_A and the α11 helix of MisA_A’. Together, these PLD- and CLPD-mediated interactions cooperatively drive longitudinal stacking of MisA hexamers.

To validate the inter-hexamer interfaces observed in the filament, we introduced mutations targeting key residues within both PLD and CLPD interfaces. MisA mutants Q45A/R48A and F87A/D88A in the PLD interface and R227A/D228A, K230D, and Y430A in the CLPD interface impaired filament formation and NAD^+^-degrading activity (Fig. 3m,n), indicating that cooperative interactions mediated by both the PLD and CLPD are required for MisA filament assembly and are essential for its activation.

### NAD^+^ recognition by MisA filament

In the above structures of MisA hexamer and filament, no density corresponding to NAD^+^ was observed despite its supplementation. To capture the NAD^+^-bound state of MisA, we incubated MisA catalytically inactive N288A mutant with m^6^dAMP and NAD^+^ for cryo-EM analysis (Extended Data Fig. 7). The resulting structure was determined at 3.4 Å resolution (Extended Data Table 1). The NAD^+^-bound MisA adopts essentially the same architecture as the substrate-free filament (Fig. 4a,b), indicating that NAD^+^ binding does not induce further global conformational changes after filament assembly.

**Fig. 4.**
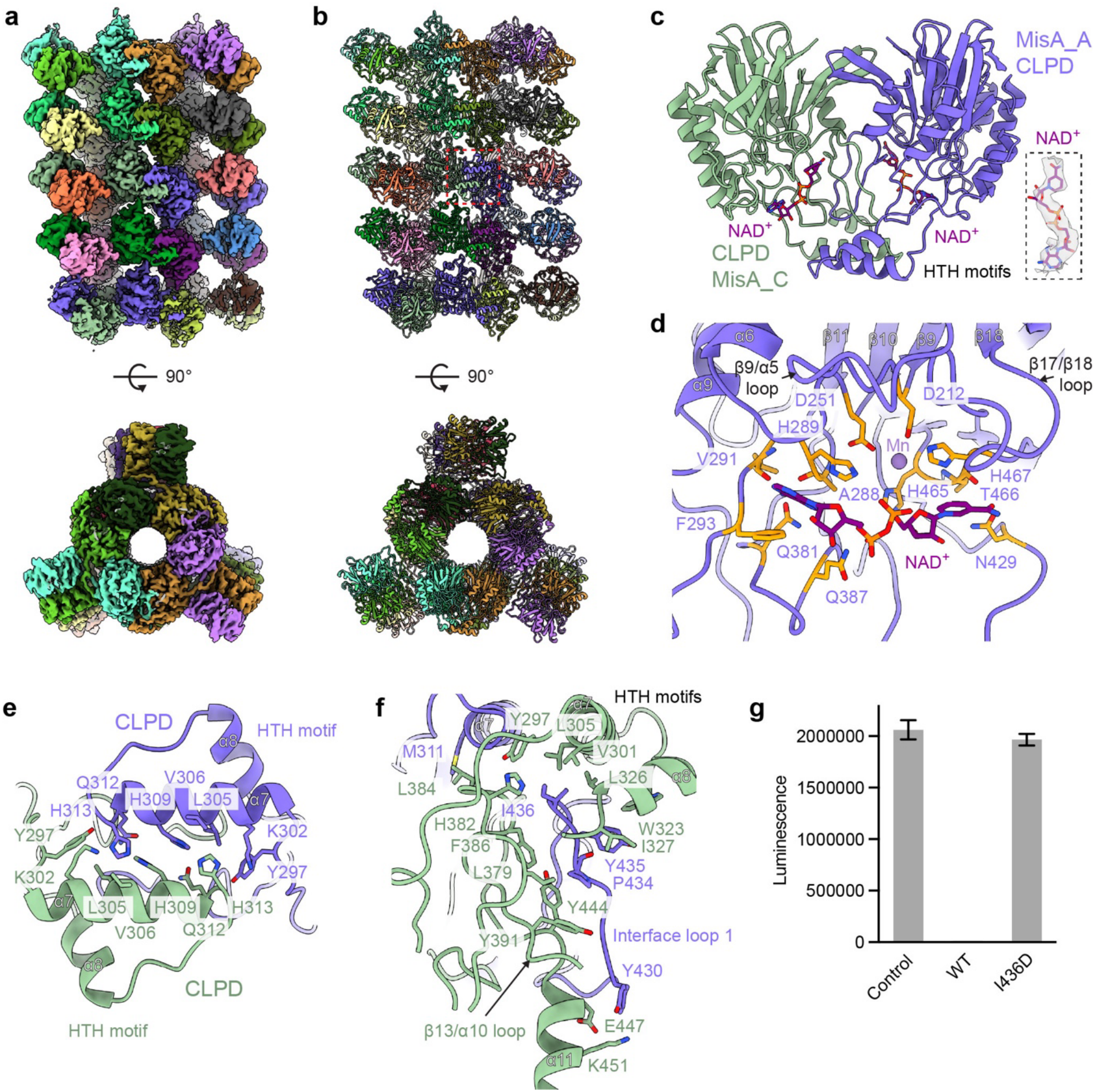
Cryo-EM structure of m^6^dAMP- and NAD^+^-bound MisA filament. **a**, Cryo-EM density map of the m^6^dAMP- and NAD^+^-bound MisA filament shown in side and top views. Densities of individual MisA protomers are colored separately. **b**, Cartoon representation of the m^6^dAMP- and NAD^+^-bound MisA filament. **c**, Overall structure of MisA_A/C CLPD dimer in the filament. NAD^+^ density is shown. **d**, Close-up view of the NAD^+^-binding site in MisA CLPD. **e**, Detailed dimerization interface of MisA_A/C HTH motifs in the filament. **f**, Additional interface of MisA_A/C HTH motifs and interface loop 1 in the filament, involving the interface loop 1, α11 helix and β13/α10 loop. **g**, NAD^+^-degrading activity of wild-type MisA and its I436D mutant. Data are presented as mean ± SD from three independent measurements.

Well-defined density of NAD^+^ was observed in the catalytic pocket of each CLPD (Fig. 4c). The adenosine moiety of NAD^+^ is recognized by A288, H289, V291, F293, and Q381 via a combination of hydrogen bonding and π–π stacking (Fig. 4d). The phosphate group of NAD^+^ is coordinated by residue Q387, while the nicotinamide riboside is positioned by N429, H465, T466, and H467. Most of these residues are conserved across species (Extended Data Fig. 4). However, in this structure, we observed only one metal ion at the catalytic site, coordinated by D212, D251, and H467.

NAD^+^ binding promotes antiparallel dimerization of the HTH motifs from neighboring CLPDs (e.g., MisA_A and MisA_C) (Fig. 4e). The HTH dimer captures the interface loops 1, generating an extensive inter-protomer interaction network adjacent to the active site (Fig. 4f). Specifically, residue I436 in the interface loop 1 inserts into a hydrophobic pocket formed by the adjacent protomer. The I436D mutant still assembled into filaments but completely lost NAD^+^-degrading activity (Fig. 4g and Extended Data Fig. 7f), demonstrating that HTH-mediated inter-protomer interaction is dispensable for filament assembly but required to establish the catalytically active state of MisA.

### Conformational changes underlying m^6^dAMP- and NAD^+^-triggered MisA activation

Structural comparison of MisA across different ligand- and substrate-binding states revealed the conformational transitions that underlie its activation. In the isolated m^6^dAMP-bound MisA hexamer, only one PLD dimer tightly docks on its cognate CLPDs, and only one of two resolved PLD is associated by m^6^dAMP, resulting in an asymmetric assembly in which the two protomers adopt distinct conformations (Fig. 2). In contrast, the m^6^dAMP-bound filament adopts a symmetric architecture, with all PLDs occupying equivalent positions relative to their associated CLPDs (Fig. 3). Formation of this symmetric assembly is accompanied by extensive conformational remodeling (Fig. 5a). The CLPD hexamer becomes flatter through unidirectional rotation of adjacent protomers (Extended Data Fig. 8a). The PLDs rotate substantially relative to the CLPDs, bringing the two m^6^dAMP-bound pockets into a face-to-face arrangement (Fig. 5b). Concomitantly, the interdomain linkers refold from an intermolecular β sheet into intertwined loops that form a domain-swapped interface, eliminating the direct PLD–CLPD contacts observed in the isolated hexamer (Extended Data Fig. 8b,c). This remodeling of the interdomain linker is caused by the disruption of the intermolecular β sheet upon m^6^dAMP binding to both PLDs (Extended Data Fig. 8d).

**Fig. 5.**
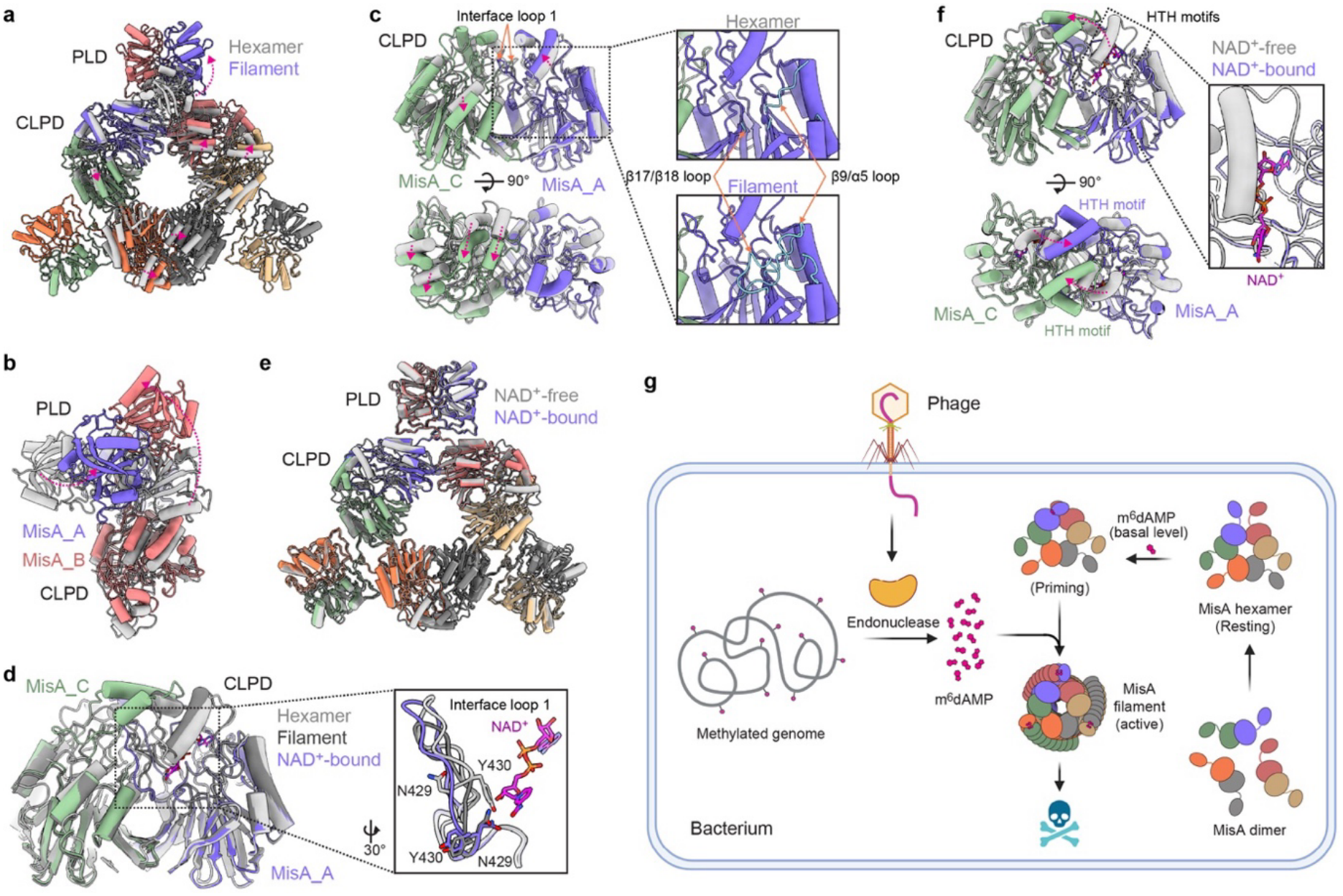
Conformational changes of MisA upon m^6^dAMP and NAD^+^ binding. **a**, Structural superimposition of MisA hexamer and the hexamer unit of the filament. MisA hexamer is colored gray, while individual protomers of the MisA hexamer unit in the filament are colored separately. The pink arrow indicates the relative motions of MisA PLDs and CLPDs when it transitions from the hexameric to filamentous state. **b**, PLDs in MisA_A/B dimer undergo conformational change upon filament formation. **c**, Conformational changes of MisA_A/C CLPD dimer upon filament formation. The β9/α5 and β17/β18 loops are colored sky blue in the right zoomed-in views. **d**, Conformational changes of interface loop 1 upon filament formation and NAD^+^ binding. m^6^dAMP-bound MisA hexamer and filament are colored light and dark gray, respectively. Two protomers (MisA_A and MisA_C) in the NAD^+^-bound MisA filament are colored slate blue and pale green, respectively. The interface loop 1 and NAD^+^ are zoomed in. **e**, Structural superimposition of the hexamer unit of MisA filament in the NAD^+^-free and bound states. The MisA hexamer unit in the NAD^+^-free state is colored gray, while individual protomers of the MisA hexamer unit in the NAD^+^-bound state are colored separately. **f**, Conformational changes of MisA_A/C HTH motifs upon NAD^+^ binding. The arrows indicate the relative motions of MisA PLDs from the NAD^+^-free to the bound state. The NAD^+^-binding sites are zoomed-in. **g**, Model for m^6^dAMP-triggered MisA assembly and activation, created with BioRender.

These rearrangements of the PLDs and the following interdomain linkers in the MisA filament propagate into the CLPDs. Upon complete occupation of the PLDs by m^6^dAMP, the two CLPDs within each dimer undergo a relative rotation (Fig. 5c). The interface loop 1 becomes mobile, whereas the β9/α5 and β17/β18 loops, which are largely disordered in the isolated hexamer, become ordered in the filament. The β9/α5 loop participates in inter-hexamer interactions, while the adjacent β17/β18 loop contributes to the formation of the NAD^+^-binding pocket. Stabilization of the β9/α5 loop through filament assembly, in turn, positions the β17/β18 loop to support substrate binding. In addition, remodeling of interface loop 1 relieves steric occlusion of the catalytic pocket by Y430, thereby rendering the active site competent for NAD^+^ binding (Fig. 5d). This conformational change also positions N429 in the interface loop 1 to directly interact with NAD^+^ in the substrate-bound state. Together, these observations indicate that complete occupancy of the PLDs by m^6^dAMP drives a global reorganization of both the PLD and CLPD, coupling filament assembly to substrate binding.

NAD^+^ binding does not alter the overall filament architecture of MisA but instead induces local remodeling of the catalytic center (Fig. 5e,f). In the NAD^+^-free filament, the catalytic center is occupied by the HTH motif, thereby blocking access to NAD^+^. NAD^+^ binding dislodges the HTH motifs of neighboring CLPDs, allowing them to dimerize and stabilize interface loop 1. These local rearrangements establish the catalytically active site, thereby coupling substrate recognition directly to phosphoesterase activation.

## Discussion

Bacterial antiviral defense systems rely on diverse mechanisms to sense infection-associated signals and activate potent immune effectors. By capturing multiple structural intermediates along the activation pathway, we elucidate the molecular mechanism underlying activation of the type I Metis effector MisA (Fig. 5g). In its resting state, MisA exists predominantly as a hexamer, preassembled from three dimers. Substoichiometric binding of m⁶dAMP stabilizes a closed PLD–CLPD conformation, likely representing the state of MisA under physiological conditions when intracellular m^6^dAMP levels are low. This basal occupation of endogenous m⁶dAMP may serve to prime the enzyme for rapid activation. Upon phage infection, complete occupation of PLDs by accumulated m⁶dAMP drives filament assembly of MisA. This ligand-driven structural transition creates an NAD^+^-binding-competent active site, whereas subsequent NAD^+^ binding induces local rearrangements within the catalytic center, thereby enabling enzyme activation. This multistep activation mechanism imposes successive structural checkpoints that prevent inappropriate depletion of the essential metabolite NAD^+^ while ensuring rapid activation upon detection of an infection-derived molecular signature through cooperative filament assembly.

Our structures further reveal a long-range allosteric mechanism mediated by supramolecular assembly. The m^6^dAMP-binding pocket within the PLD is separated from the catalytic center of the CLPD by approximately 60 Å in the active state, precluding direct local communication between the two sites. Instead, ligand binding is transmitted through coordinated reorganization of the entire oligomeric architecture. The asymmetric PLD arrangement in the priming hexamer is converted into a symmetric dimer within the filament, accompanied by domain swapping of the interdomain linkers, coordinated rotation of CLPDs and stabilization of structural elements surrounding the active site. Subsequent substrate binding provides an additional layer of regulation by displacing the HTH motif from the catalytic pocket and stabilizing the adjacent loops required for catalysis. Together, these findings establish a hierarchical allosteric pathway in which ligand binding, supramolecular assembly, and substrate binding sequentially activate a potentially self-toxic immune effector.

Our findings also expand the functional repertoire of both PLDs and CLPDs. PLDs have previously been characterized primarily as readers of modified nucleic acids involved in RNA metabolism and epigenetic regulation^23,24^. In contrast, the MisA PLD selectively binds the free modified nucleotide m^6^dAMP, a degradation product of methylated host genomic DNA during phage infection, demonstrating that this protein family has evolved to detect a diffusible metabolic signal rather than intact nucleic acids^6^. Although MisA PLD retains the conserved aromatic cage characteristic of methylated nucleotide recognition^25,26^, ligand binding uniquely drives formation of a symmetric PLD dimer in which both protomers contribute to ligand coordination, revealing that PLDs function not merely as epigenetic readers but also as allosteric switches that couple ligand sensing to high-order assembly. Likewise, MisA illustrates how a conserved calcineurin-like phosphoesterase has been repurposed into a tightly regulated immune effector. Whereas most characterized members of this family hydrolyze diverse phosphoester substrates constitutively^22^, MisA integrates ligand sensing with cooperative filament assembly to ensure that its NAD^+^-degrading activity is activated only during phage infection. These observations suggest that the modular combination of conserved sensor and catalytic domains provides an effective evolutionary strategy for generating highly regulated immune effectors. *N*^6^-methyladenine is the predominant DNA modification in bacteria and plays crucial roles in chromosome replication, DNA repair, and gene expression regulation^27^. It is also involved in the restriction-modification system to defend against phage infection, in which methylation protects host DNA from restriction endonucleases while leaving invading, unmethylated phage DNA susceptible to cleavage. However, the type I Metis antiphage system employs a novel mechanism to sense m^6^dAMP released from methylated genomic DNA following endonuclease-mediated degradation^6^. Thus, the same DNA modification that enables phages to evade one layer of host defense is converted into an infection-associated molecular signature that activates another.

The structures of *E. coli* ECOR28 PUA-Cal in dimeric, hexameric, and filamentous states were reported in a recent preprint^21^. Comparing their reported structural features with our MisA structures reveals notable regulatory differences. In the absence of phage infection, resting MisA exists as a dimer or hexamer, with basal levels of m^6^dAMP likely priming it for activation, whereas PUA-Cal forms AMP-bound inhibitory dimers and hexamers^21^. Specifically, MisA PLD is flexibly linked to CPLD in the resting state, and only two of six PLDs were resolved in the m^6^dAMP-bound primed state. By contrast, the PUA-Cal hexamer is fully occupied by the inhibitor AMP. These comparisons indicate that MisA homologs across different bacterial strains have evolved distinct regulatory mechanisms to control their antiviral activity. Because the substrate-bound structure of the PUA-Cal filament has not been determined, it remains unclear whether substrate-induced HTH release also occurs in PUA-Cal.

In summary, our study captures the full spectrum of MisA functional states, including the resting, ligand-bound priming, ligand-induced filamentous, and substrate-bound active states, enabling reconstruction of the complete activation pathway. These findings reveal a molecular mechanism by which an infection-derived methylated nucleotide activates an antiviral NAD^+^ phosphoesterase through hierarchical allosteric remodeling and supramolecular assembly. This modified-nucleotide-triggered activation strategy highlights a broader regulatory paradigm likely shared across the rapidly expanding landscape of bacterial immune systems.

## Supporting information

BioRender Publication Licensing

## Methods

### Protein expression and purification

The coding sequence of MisA from *E. coli* 401675 (NCBI reference sequence: WP_250275160.1) was chemically synthesized by Tsingke Biotech and subcloned into the pET-28a expression vector, which harbors an N-terminal 6×His tag and a SUMO fusion tag. Plasmids were transformed into *E. coli* BL21(DE3) for recombinant expression. The recombinant strains were cultured in LB medium at 220 rpm and 37 °C. When the OD600 reached 0.6, protein expression was induced by supplementing the culture with 0.1 mM IPTG, 5 mM MgCl2, 0.1 mM MnCl2, and 0.2 mM FeCl3, and the culture was incubated at 16 °C for a further 16 h. After induction, bacterial pellets were collected by centrifugation, resuspended and sonicated in Lysis Buffer containing 20 mM Tris-HCl pH 7.5, 1 M NaCl, 10% glycerol, 20 mM imidazole and 1 mM PMSF. The lysate was then centrifuged at 16000 rpm for 60 min at 4 °C. Proteins were purified using Ni-NTA beads (Smart Lifesciences) according to the manufacturer’s protocol. The target protein was eluted with Elution Buffer (20 mM Tris-HCl pH 7.5, 1 M NaCl, 10% glycerol, 400 mM imidazole). The eluted protein was dialyzed against Dialysis Buffer (20 mM Tris-HCl pH 7.5, 250 mM NaCl, 10% glycerol), and then digested with 0.05 mg/mL home-made ULP1 protease at 4 °C for 4 h. After digestion, the sample was loaded onto Ni-NTA beads again. The flow-through, as well as samples from Wash Buffers (20 mM Tris-HCl pH 7.5, 250 mM NaCl, 10% glycerol, 20-40 mM imidazole), were collected. The target proteins were subsequently concentrated, filtered, and further purified on a Superdex 200 Increase 10/300 GL column (Cytiva) pre-equilibrated with SEC Buffer HN100 (20 mM HEPES pH 7.5, 100 mM NaCl) for biochemical and structural studies. Samples were detected by SDS-polyacrylamide gel electrophoresis (SDS–PAGE) and Coomassie blue staining. The fractions containing pure samples were collected and concentrated with an Amicon Centrifugal Filter Unit (Merck Millipore). Samples were snap-frozen in liquid nitrogen and stored at −80 °C for biochemical experiments, and freshly purified samples were used for cryo-EM studies.

### *In vitro* NAD^+^ hydrolase assay

m^6^dATP (Jena Bioscience) was diluted to 10 mM in apyrase buffer (New England Biolabs), then incubated with 1 U apyrase (New England Biolabs) in a 50 μL reaction at 30 °C for 1 h to yield m^6^dAMP. For the downstream reaction, 100 µM NAD^+^ (Sigma-Aldrich) was incubated with 1 µM MisA in a buffer of 20 mM HEPES pH 7.5, 100 mM NaCl, 50 µM MnCl2, with 10 µM m^6^dAMP for 60 min at 37°C. The reaction products were diluted 1:20 in phosphate-buffered saline (PBS). 11 µL of the diluted reaction was mixed with 11 µL of NAD/NADH-Glo™ detection reagent (Promega), and then the 20 µL mixture was transferred to each well of a 384-well white OptiPlate™ (Revvity). Plates were incubated at 25°C for 60 min and luminescence was measured in an Infinite 200 plate reader (TECAN).

### High-performance liquid chromatography (HPLC)

NMN and AMP were purchased from Aladdin Scientific. Each sample was diluted with H2O to a final concentration of 30 µg/mL. 3 μL of each sample and MisA reaction product were analyzed on a CORTECS T3 column (Waters) with an ACQUITY Arc system (Waters) and eluted with a 0.1% (v/v) phosphoric acid aqueous solution for a total duration of 15 minutes. The column was maintained at a constant temperature of 30 ℃ throughout the analysis. Ultraviolet (UV) absorption was recorded at 254 nm.

### Liquid chromatography–tandem mass spectrometry (LC–MS/MS)

To identify endogenous ligand bound in MisA hexamer, purified MisA was concentrated and boiled at 95°C for 10 min. The sample was centrifuged at 14000 rpm for 30 min, and then analyzed by LC-MS/MS. The sample was analyzed on an ExionLC AD coupled to X500B QTOF Mass Spectrometry System (SCIEX). An ACQUITY UPLC HSS T3 column (Waters) was used to separate the ligand in the sample. The mobile phase A is 0.1% formic acid in water, and the mobile phase B is 0.1% formic acid in acetonitrile. Ultraviolet (UV) absorption was recorded at wavelengths of 254 and 210 nm. Mass spectrometric data were acquired in both positive and negative ESI modes using the TOF MS–Product Ion–Information-Dependent Acquisition (IDA) workflow. Full-scan TOF MS (MS1) spectra were acquired over an m/z range of 100–2000 with a declustering potential of 80 V, a collision energy of 10 V, and an accumulation time of 0.15 s. For MS/MS acquisition, product ion spectra were recorded over an m/z range of 50–1500 using collision-induced dissociation with a collision energy of 40 ± 20 eV and an accumulation time of 0.07 s. IDA selection criteria were configured to trigger MS/MS fragmentation for up to 8 candidate ions per cycle with an intensity threshold of 100 cps, dynamic background subtraction enabled, and dynamic exclusion set to exclude former target ions for 4 s after 3 occurrences.

### Mass photometry

Mass photometry analysis was conducted using a TwoMP MassFluidix HC mass photometer (Refeyn). A pre-assembled 6-well disposable Refeyn sample cartridge was placed on the motorized sample stage, and each well was used for an independent measurement. Briefly, 19 μL MP Assay Buffer (20 mM HEPES, 250 mM NaCl) was loaded into each well, followed by optical focusing of the instrument. Then, 1 μL of 100 nM purified MisA (diluted from a 1 μM stock) was added. After automated focusing, data were acquired for 60 s with Refeyn AcquireMP (Refeyn) and processed using DiscoverMP (Refeyn). BSA was used as the calibration standard to evaluate mass accuracy. Histogram Gaussian fitting was applied in DiscoverMP to calculate the apparent molecular mass of MisA species.

### Negative stain EM

Wild-type MisA and mutant samples were diluted to final concentrations of 0.05 mg/mL for negative stain EM analysis. Carbon-coated 400-mesh copper grids (EMCN, CF300-Cu) were subjected to glow discharge to improve hydrophilicity. A 5 μL drop of each sample was loaded onto the grid and adsorbed for 1 min. Excess sample liquid was blotted off with filter paper. Negative staining was performed sequentially with 2% uranyl acetate: a short staining step of 5 s, followed by blotting to remove excess stain, and a second prolonged staining step of 1 min, followed by blotting again. The stained grids were air-dried completely prior to imaging. TEM imaging of MisA was performed on a Talos L120C microscope (Thermo Fisher Scientific) operating at 120 kV, and micrographs were captured using a Ceta camera at a magnification of 92,000×.

### Cryo-EM sample preparation

Purified MisA with or without 2 mM NAD^+^ was diluted directly to 1 mg/mL. For the MisA filament sample, purified MisA was concentrated to 8 mg/mL. m⁶dAMP and MnCl2 were added to final concentrations of 0.5 mM each, while NAD^+^ was added to a final concentration of 1 mM. Then the sample was incubated on ice for 5 min to induce filament assembly. For the MisA N288A filament sample with NAD^+^, purified MisA N288A was concentrated to 4 mg/mL. m⁶dAMP and MnCl2 were added to a final concentration of 0.5 mM, while NAD^+^ was added to a final concentration of 1 mM, followed by incubation on ice for 30 min to induce filament assembly.

The samples were applied onto glow-discharged holey carbon gold grids (Quantifoil Au 300 mesh, R1.2/1.3). Cryo-EM grids were prepared using a Vitrobot Mark IV System (Thermo Fisher Scientific) at 100% humidity. Grids were held for 10 s, blotted for 2.5 s, and subsequently plunged into liquid ethane.

### Cryo-EM data collection and image processing

All grids were screened and all cryo-EM datasets were acquired on a 200 kV Glacios TEM (Thermo Fisher Scientific). Low-dose dose-fractionation imaging was applied to minimize radiation damage and beam-induced motion, with the defocus range set to −1.4 to −2.0 μm. Automated data acquisition was performed using EPU software, and a beam-image shift strategy was utilized to improve collection efficiency. A total of 1,774, 1,461 and 2,186 movie stacks were collected for the samples of MisA, MisA with m^6^dAMP and with m^6^dAMP and NAD^+^.

Data processing was performed on CryoSPARC^28^. Frame alignment and motion correction were carried out with patch motion correction, followed by patch CTF estimation. Micrographs with better than 10 Å resolution and relative ice thickness ranging from 1 to 1.1 were selected for particle picking. For MisA hexamer, particles were initially picked up with Topaz using a pretrained model^29^. Class averages representing projections in different orientations, selected from the second round of 2D classification, were used as templates to train the Topaz model. Then the generated model was used to pick particles for the entire dataset. For MisA filament, particles were initially picked up with Blob picker. Class averages representing projections in different orientations, selected from the second round of 2D classification, were used as templates for template picking.

Particles were sorted by 2D classification, and particles with clear structural features were chosen for generating initial maps. After several cycles of *ab-initio* reconstruction and heterogeneous refinement, particles from the best class of heterogeneous refinement were applied to non-uniform refinement followed by local refinement^30^. The gold-standard FSC threshold of 0.143 was used to assess the final resolution. DeepEMhancer was used to sharpen maps and improve map quality^31^.

### Model building and refinement

The MisA model predicted by AlphaFold3 was dissected into two segments, PLD and CLPD, which were independently docked into the cryo-EM density map of the apo MisA hexamer in UCSF Chimera X. The initial models were iteratively built manually in Coot^32^ and refined using real-space refinement in Phenix^33,34^. The refined model was again dissected into two segments and docked to other cryo-EM maps, followed by manual building in Coot and real-space refinement in Phenix. Secondary structure restraint was applied during real-space refinement. Model validation was performed in Molprobity^35,36^. Representative cryo-EM images, 2D class averages, and 3D maps of each complex are shown in Extended Data Figs. 2, 5, and 7. Data collection and processing, model refinement and statistics are shown in Extended Data Table 1. Structural images were generated in UCSF ChimeraX^37^.

## Data availability

All data in this study are available from the corresponding authors upon request. The cryo-EM density maps generated in this study have been deposited in the Electron Microscopy Data Bank (EMDB) under accession codes EMD-81968, EMD-81971, EMD-81975, EMD-81976, EMD-81977, EMD-81979, EMD-81999 and EMD-82000. The coordinates have been deposited in the Worldwide Protein Data Bank (wwPDB) under accession codes 43LV, 43LY, 43MA, 43MV.

## Acknowledgements

We thank Dr. Zhejian Ji at Westlake University for kindly sharing the ULP1 expression plasmid. We thank the staff at the Cryo-EM and Crystallography Facilities of Westlake University and the Analysis Center of Agrobiology and Environmental Sciences of Zhejiang University for their technical assistance in Cryo-EM, mass photometry, HPLC, and LC-MS/MS experiments. This work was supported by the High-level Talents Special Support Program of Zhejiang Province (2023R5245 to Z.S.), the National Natural Science Foundation of China (32271264 to Z.S.), the Special Fund of the State Key Laboratory of Gene Expression (SKLGE-ZX-2025007 to Z.S.), the Zhejiang Key Laboratories Project (2024E10052 to Z.S.), the “Pioneer” and “Leading Goose” R&D Program of Zhejiang Province (2024SSYS0033 to Z.S.) and the Westlake Education Foundation (to Z.S.).

## Author contributions

Z.S. and X.Y. conceived and supervised the project. K.P., H.W., G.C., Y.Z., and X.L. performed protein purification and biochemical analysis. H.W., J.Y., J.L., and X.L. performed Cryo-EM grid preparation and data collection. Z.S. processed cryo-EM data and built models. K.P., X.S., Z.Y., X.Y., and Z.S. analyzed the data. Z.S. prepared the manuscript with input from all authors.

## References

1. Hampton, H.G., Watson, B.N.J. & Fineran, P.C. The arms race between bacteria and their phage foes. Nature 577, 327–336 (2020).

2. Getz, L.J. & Maxwell, K.L. Diverse Antiphage Defenses Are Widespread Among Prophages and Mobile Genetic Elements. Annu Rev Virol 11, 343–362 (2024).

3. Georjon, H. & Bernheim, A. The highly diverse antiphage defence systems of bacteria. Nat Rev Microbiol 21, 686–700 (2023).

4. Lopatina, A., Tal, N. & Sorek, R. Abortive Infection: Bacterial Suicide as an Antiviral Immune Strategy. Annu Rev Virol 7, 371–384 (2020).

5. Ledvina, H.E. & Whiteley, A.T. Conservation and similarity of bacterial and eukaryotic innate immunity. Nat Rev Microbiol 22, 420–434 (2024).

6. Osterman, I. et al. Bacteria sense virus-induced genome degradation via methylated mononucleotides. Science, eaed6782 (2026).

7. Gao, L. et al. Diverse enzymatic activities mediate antiviral immunity in prokaryotes. Science 369, 1077–1084 (2020).

8. Doron, S. et al. Systematic discovery of antiphage defense systems in the microbial pangenome. Science 359, eaar4120 (2018).

9. Millman, A., et al. Bacterial Retrons Function In Anti-Phage Defense. Cell 183, 1551–1561 e12 (2020).

10. Cohen, D. et al. Cyclic GMP-AMP signalling protects bacteria against viral infection. Nature 574, 691–695 (2019).

11. Johnson, A.G. et al. Bacterial gasdermins reveal an ancient mechanism of cell death. Science 375, 221–225 (2022).

12. Gao, L.A. et al. Prokaryotic innate immunity through pattern recognition of conserved viral proteins. Science 377, eabm4096 (2022).

13. Bernheim, A. et al. Prokaryotic viperins produce diverse antiviral molecules. Nature 589, 120–124 (2021).

14. Millman, A. et al. An expanded arsenal of immune systems that protect bacteria from phages. Cell Host Microbe 30, 1556–1569 e5 (2022).

15. Tal, N. et al. Cyclic CMP and cyclic UMP mediate bacterial immunity against phages. Cell 184, 5728–5739 e16 (2021).

16. Garb, J. et al. Multiple phage resistance systems inhibit infection via SIR2-dependent NAD(+) depletion. Nat Microbiol 7, 1849–1856 (2022).

17. Koopal, B. et al. Short prokaryotic Argonaute systems trigger cell death upon detection of invading DNA. Cell 185, 1471–1486 e19 (2022).

18. Essuman, K., Milbrandt, J., Dangl, J.L. & Nishimura, M.T. Shared TIR enzymatic functions regulate cell death and immunity across the tree of life. Science 377, eabo0001 (2022).

19. Ofir, G. et al. Antiviral activity of bacterial TIR domains via immune signalling molecules. Nature 600, 116–120 (2021).

20. Nicastro, G.G., Burroughs, A.M., Iyer, L.M. & Aravind, L. Functionally comparable but evolutionarily distinct nucleotide-targeting effectors help identify conserved paradigms across diverse immune systems. Nucleic Acids Res 51, 11479–11503 (2023).

21. Zhang, Z., et al. A methylome-derived m(6)-dAMP trigger assembles a PUA-Cal-HAD immune filament that depletes dNTPs to abort phage infection. bioRxiv (2026).

22. Matange, N., Podobnik, M. & Visweswariah, S.S. Metallophosphoesterases: structural fidelity with functional promiscuity. Biochem J 467, 201–16 (2015).

23. Cerrudo, C.S., Ghiringhelli, P.D. & Gomez, D.E. Protein universe containing a PUA RNA-binding domain. FEBS J 281, 74–87 (2014).

24. Perez-Arellano, I., Gallego, J. & Cervera, J. The PUA domain - a structural and functional overview. FEBS J 274, 4972–84 (2007).

25. Xu, C. et al. Structural basis for selective binding of m6A RNA by the YTHDC1 YTH domain. Nat Chem Biol 10, 927–9 (2014).

26. Luo, S. & Tong, L. Molecular basis for the recognition of methylated adenines in RNA by the eukaryotic YTH domain. Proc Natl Acad Sci U S A 111, 13834–9 (2014).

27. Boulias, K. & Greer, E.L. Means, mechanisms and consequences of adenine methylation in DNA. Nat Rev Genet 23, 411–428 (2022).

28. Punjani, A., Rubinstein, J.L., Fleet, D.J. & Brubaker, M.A. cryoSPARC: algorithms for rapid unsupervised cryo-EM structure determination. Nat Methods (2017).

29. Bepler, T. et al. Positive-unlabeled convolutional neural networks for particle picking in cryo-electron micrographs. Nat Methods (2019).

30. Rubinstein, J.L. & Brubaker, M.A. Alignment of cryo-EM movies of individual particles by optimization of image translations. J Struct Biol 192, 188–95 (2015).

31. Sanchez-Garcia, R. et al. DeepEMhancer: a deep learning solution for cryo-EM volume post-processing. Commun Biol 4, 874 (2021).

32. Emsley, P., Lohkamp, B., Scott, W.G. & Cowtan, K. Features and development of Coot. Acta Crystallogr D Biol Crystallogr 66, 486–501 (2010).

33. Adams, P.D. et al. PHENIX: a comprehensive Python-based system for macromolecular structure solution. Acta Crystallogr D Biol Crystallogr 66, 213–21 (2010).

34. Afonine, P.V. et al. Real-space refinement in PHENIX for cryo-EM and crystallography. Acta Crystallogr D Struct Biol 74, 531–544 (2018).

35. Afonine, P.V. et al. New tools for the analysis and validation of cryo-EM maps and atomic models. Acta Crystallogr D Struct Biol 74, 814–840 (2018).

36. Williams, C.J. et al. MolProbity: More and better reference data for improved all-atom structure validation. Protein Sci 27, 293–315 (2018).

37. Goddard, T.D. et al. UCSF ChimeraX: Meeting modern challenges in visualization and analysis. Protein Sci 27, 14–25 (2018).

38. Robert, X. & Gouet, P. Deciphering key features in protein structures with the new ENDscript server. Nucleic Acids Res 42, W320–4 (2014).

39. Madeira, F. et al. Search and sequence analysis tools services from EMBL-EBI in 2022. Nucleic Acids Res 50, W276–W279 (2022).

