## Supplemental information for "Methylated Nucleotide Sensing Activates the Type I Metis Antiphage System through Supramolecular Assembly"

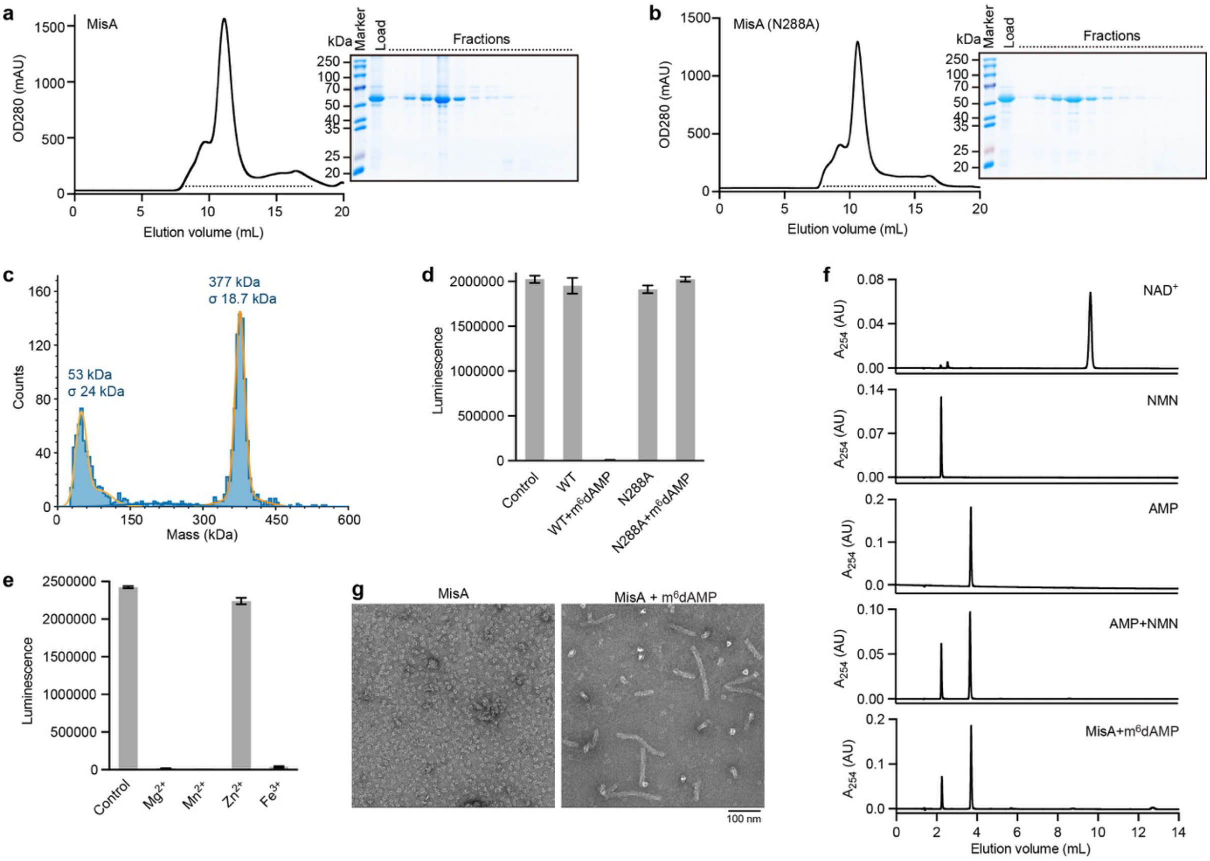

**Extended Data Fig. 1 | Biochemical characterization of MisA.** **a,b**, Size-exclusion chromatography chromatograms (left) and SDS-PAGE analysis of purification fractions (right) for wild-type MisA (**a**) and its catalytically inactive N288A mutant (**b**). The load and fractions from the peak are shown on the gels. **c**, Mass photometry analysis of purified *E. coli* MisA. **d**, $NAD^+$-degrading activities of wild-type MisA and its N288A mutant in the absence or presence of $m^6$dAMP, measured using a luminescence-based $NAD^+$ hydrolysis assay. Data are presented as mean ± SD from three independent measurements. **e**, Dependence of metal ions for MisA activity. Data are presented as mean ± SD from three independent measurements. **f**, HPLC analysis of $NAD^+$ hydrolysis by MisA in the presence of $m^6$dAMP. Chromatograms of $NAD^+$, NMN, AMP, an NMN/AMP standard mixture, and the MisA reaction products are shown. **g**, Negative stain EM micrographs of MisA in the absence and presence of $m^6$dAMP.

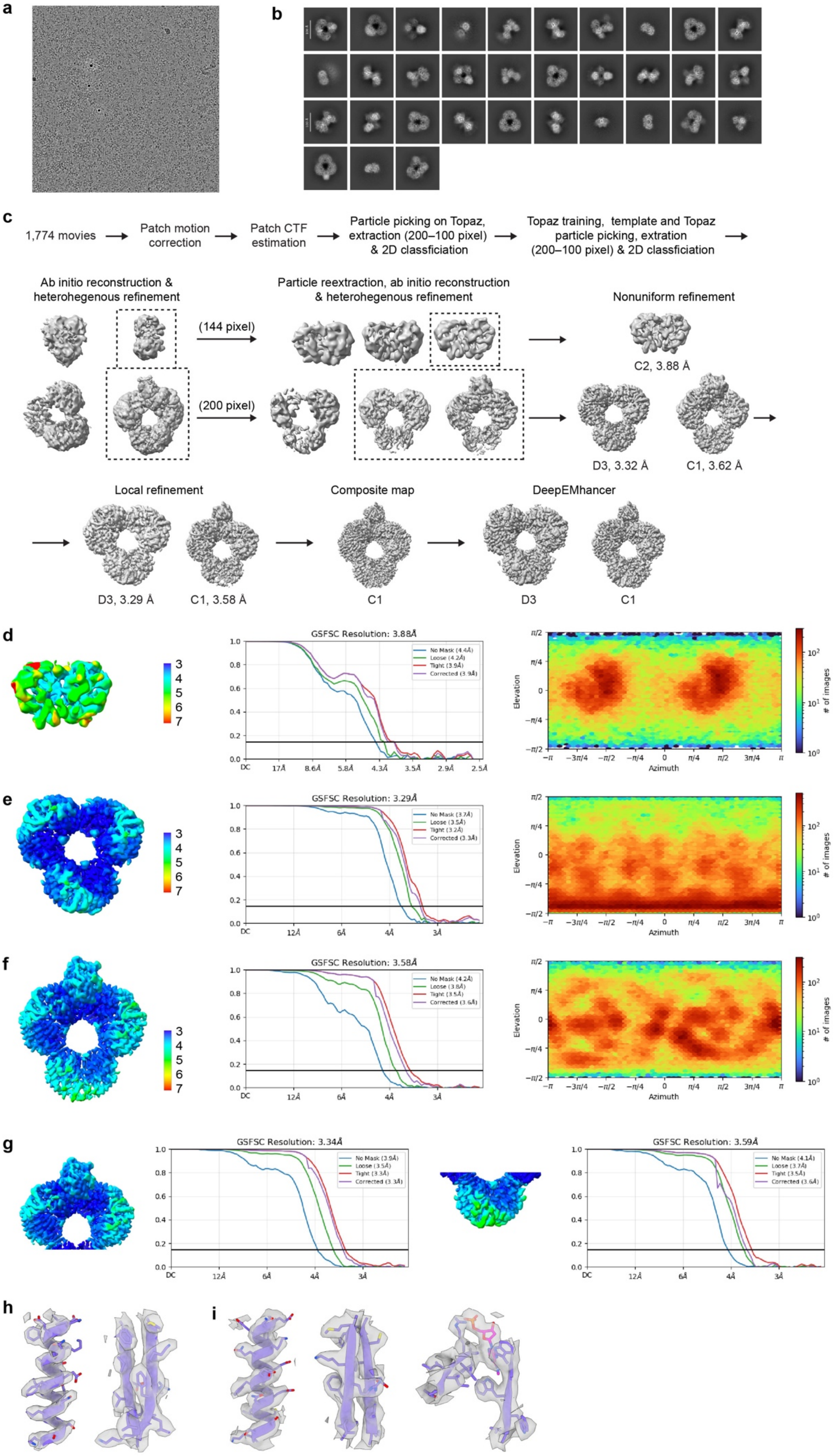

a
b
c
1,774 movies
Patch motion correction
Patch CTF estimation
Particle picking on Topaz, extraction (200–100 pixel) & 2D classficiation
Topaz training, template and Topaz particle picking, extration (200–100 pixel) & 2D classficiation
Ab initio reconstruction & heterohegenous refinement
(144 pixel)
(200 pixel)
Particle reextraction, ab initio reconstruction & heterohegenous refinement
Nonuniform refinement
C2, 3.88 Å
D3, 3.32 Å
C1, 3.62 Å
Local refinement
D3, 3.29 Å
C1, 3.58 Å
Composite map
C1
DeepEMhancer
D3
C1
d
3 4 5 6 7
GSFSC Resolution: 3.88Å
No Mask (4.4Å)
Loose (4.2Å)
Tight (3.9Å)
Corrected (3.9Å)
1.0 0.8 0.6 0.4 0.2 0.0
DC 17Å 8.6Å 5.8Å 4.3Å 3.5Å 2.9Å 2.5Å
Elevation
$\pi/2$ $\pi/4$ 0 $-\pi/4$ $-\pi/2$
Azimuth
$-\pi$ $-3\pi/4$ $-\pi/2$ $-\pi/4$ 0 $\pi/4$ $\pi/2$ $3\pi/4$ $\pi$
# of images
$10^2$ $10^1$ $10^0$
e
3 4 5 6 7
GSFSC Resolution: 3.29Å
No Mask (3.7Å)
Loose (3.5Å)
Tight (3.2Å)
Corrected (3.3Å)
1.0 0.8 0.6 0.4 0.2 0.0
DC 12Å 6Å 4Å 3Å
Elevation
$\pi/2$ $\pi/4$ 0 $-\pi/4$ $-\pi/2$
Azimuth
$-\pi$ $-3\pi/4$ $-\pi/2$ $-\pi/4$ 0 $\pi/4$ $\pi/2$ $3\pi/4$ $\pi$
# of images
$10^2$ $10^1$ $10^0$
f
3 4 5 6 7
GSFSC Resolution: 3.58Å
No Mask (4.2Å)
Loose (3.8Å)
Tight (3.5Å)
Corrected (3.6Å)
1.0 0.8 0.6 0.4 0.2 0.0
DC 12Å 6Å 4Å 3Å
Elevation
$\pi/2$ $\pi/4$ 0 $-\pi/4$ $-\pi/2$
Azimuth
$-\pi$ $-3\pi/4$ $-\pi/2$ $-\pi/4$ 0 $\pi/4$ $\pi/2$ $3\pi/4$ $\pi$
# of images
$10^2$ $10^1$ $10^0$
g
GSFSC Resolution: 3.34Å
No Mask (3.9Å)
Loose (3.5Å)
Tight (3.3Å)
Corrected (3.3Å)
1.0 0.8 0.6 0.4 0.2 0.0
DC 12Å 6Å 4Å 3Å
GSFSC Resolution: 3.59Å
No Mask (4.1Å)
Loose (3.7Å)
Tight (3.5Å)
Corrected (3.6Å)
1.0 0.8 0.6 0.4 0.2 0.0
DC 12Å 6Å 4Å 3Å
h
i

**Extended Data Fig. 2 | Cryo-EM data processing for MisA.** **a**, Motion-corrected cryo-EM micrograph of MisA. **b**, Selected 2D class averages for 3D reconstruction. **c**, Workflow of cryo-EM data processing. **d**, Local resolution map, FSC curves, and particle distribution for the map of MisA dimer. **e**, Local resolution map, FSC curves, and particle distribution for the map of MisA hexamer. **f**, Local resolution map, FSC curves, and particle distribution for the map of $m^6dAMP$-bound MisA hexamer. **g**, Local resolution map and FSC curves for the locally refined map of $m^6dAMP$-bound MisA hexamer. **h**, Sample cryo-EM densities and corresponding models of $m^6dAMP$-bound MisA hexamer.

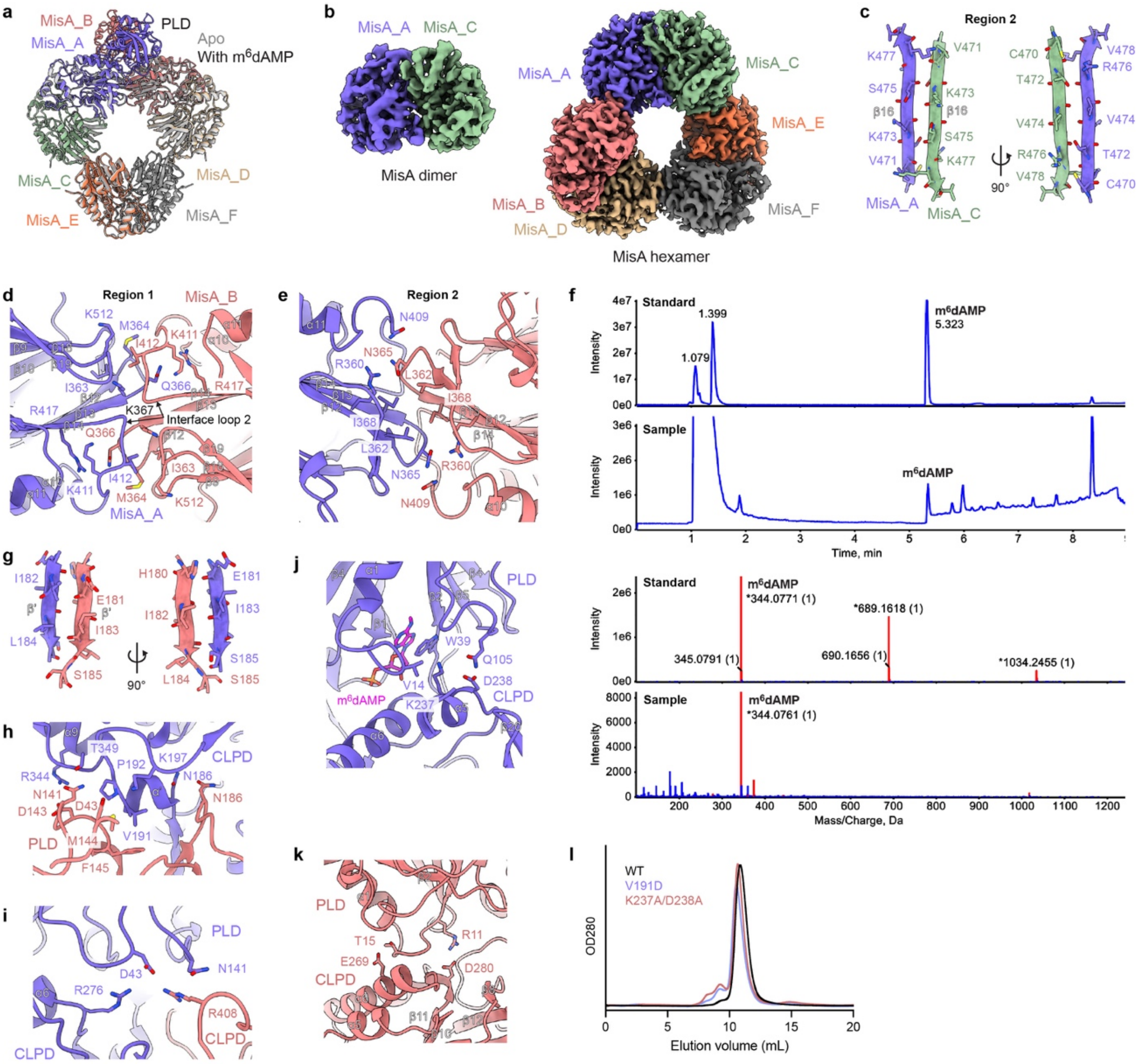

**Extended Data Fig. 3 | Structural analysis of MisA hexamer. a**, Overlay of MisA hexamer in apo and $m^6$dAMP-bound states. Individual protomers in $m^6$dAMP-bound MisA hexamer are colored separately. **b**, Map comparison of MisA dimer (left) and hexamer (right). Densities of individual MisA protomers are colored separately. **c**, Close-up view of MisA_A/C CLPD interface region 2, formed by an intermolecular β-sheet. **d**, Close-up view of MisA_A/B CLPD interface region 1, involving interface loop 2. **e**, Close-up view of MisA_A/B CLPD interface region 2. **f**. LC–MS/MS analysis of MisA-bound endogenous ligand. $m^6$dAMP as a standard. **g–i**, Intermolecular interfaces of MisA_A/B dimer. **j,k**, Intramolecular interactions of MisA_A **(j)** and MisA_B **(k)**. **l**, Overlay of size-exclusion chromatography chromatograms for wild-type MisA and its two mutants, V191D and K237A/D238A.

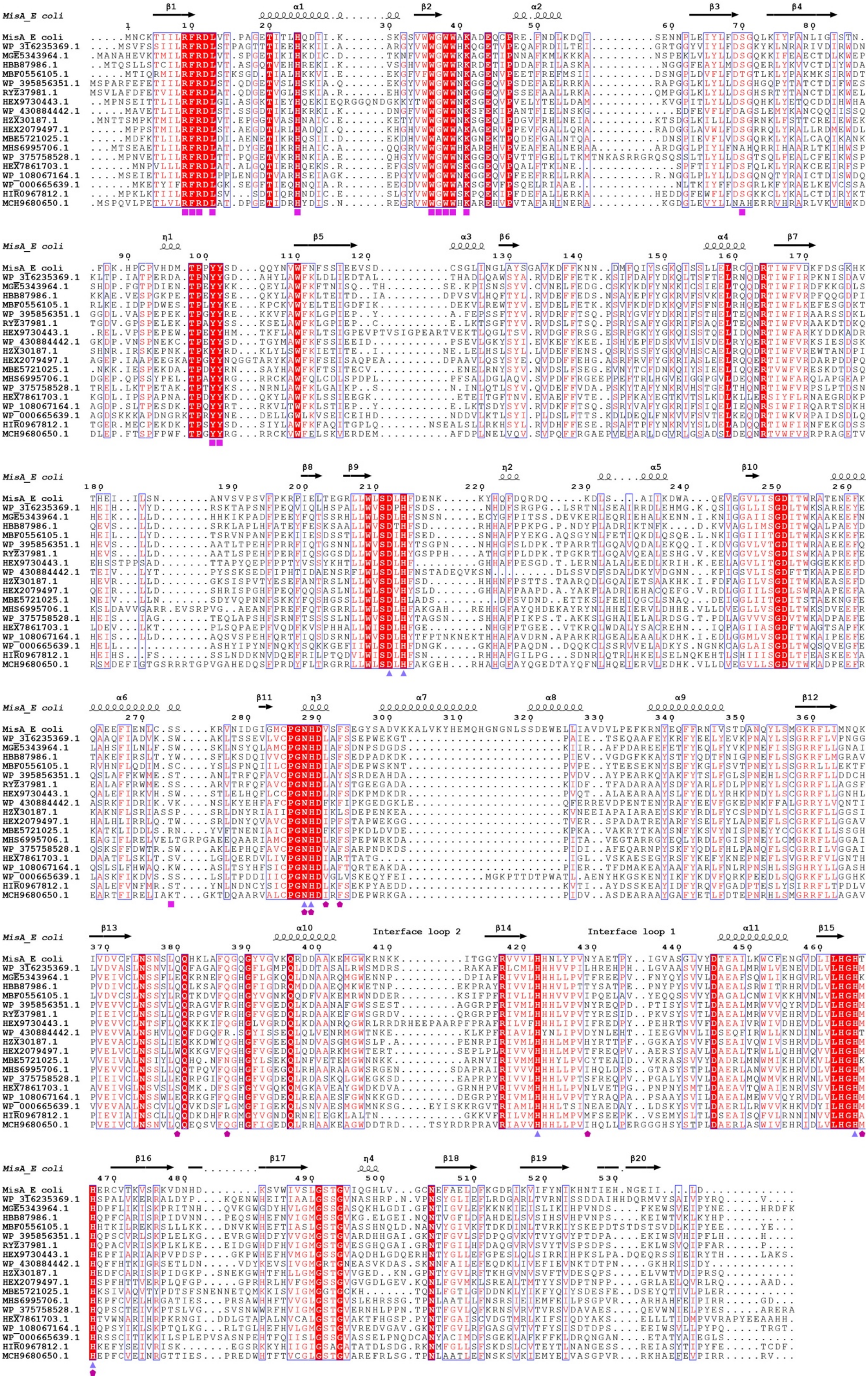

β1 α1 β2 α2 β3 β4
MisA_E coli
1 10 20 30 40 50 60 70 80
MisA_E coli .....MNCKTIILRFRDLVT.PAGETITLHQDII.K......SKGSVWWGWWAKADEQCPRE.FNDLKDQI.........SENNPLEIYLFDSGQLKIYFANLIGISTN.
WP_316235369.1 ....MSVFSSIILRFRDLSTPAGTTTIEEHKKII.A......ARGYVWWGWWHKQGETVPEQAFRDILTEI.........GRTGGYVIYLFDSGKYKLNRARIVDIRWDN
MGE5343964.1 .MANAHEVKTMILRFRDLVT.SPGETIKIHKDIC.D......TKNFVWWGWWKKAGETIPNNAFKMLKKKA.........NSPEKLVLYLLDSGQKKIFEAECTDLKWEP
HBB87986.1 ..MTQSLLSTCILRFRDLVT.ASGQTVEHHREKI.K......VSGHVWWGWWRKRDETIPDDAFRILASKA..........NGGGFEAYLMDSGQERLYKVVCTDIYWDA
MBF0556105.1 .....MTIQRMILRFRDLSTKSGD.TIALHKKVI.E......EKGFVFWGWWNKAGENVPEETFREFMSII.........DSNGPLDVFLFDTGTLKLYPAKMKSIRWDT
WP_395856351.1 MSPARFEFETIILRFRDLST.QDGETVSLHSKIA.Q......EKGYVWWGWWNKGGEQVPSDEFAELRRKA.........RAPGGLKLYLLDSGHGQPYTATCTDIFWES
RYZ37981.1 MSVLAFDFETVILRFRDLAT.QDGETVGLHSKIA.R......EHGYVWWGWWNKGGEQVPSSEFAALLRKA.........QMPGGLKLYLLDSGHSRTYTANCTDIKWEL
HEX9730443.1 ..MPNSEITTLILRFRDLGI.ASGKTIEYHQEKIEQRGGQNDGKKYTWWGWWNKSGEQVPVELYTELLDAM..........KVGPITLYLLDSGQHKLYETQCDDIHWHA
WP_430884442.1 .....MAVETLILRFRDLST.SSGDTIKLHKRKI.K......DNGFVWWGWWNKSFEKIPANTFIELNSKG............EDFEVFLFDAGSLEMYKANCQQIISSQ
HZX30187.1 .MNTTSMPKTMILRFRDLVT.EPGGTVASHNAIC.E......KETYVWWGWWNKSGEQIPDGVFRHLNEIA.........KTSDGLKILLLDSGRNKLFSTTCREIEWEK
HEX2079497.1 .....MPPSTMILRFRDLST.AEGDTLRLHADQI.Q......KHGHVWWGWWAKAGERVPPEVFGALLQRA.........RADGGLAVWLFDSGRRQLYRALLRDMEWDL
MBE5721025.1 .....MDFKTLILRFRDLDI.AENETIKRHQSII.D......EKDHVWWAWWKKGNEKTPQDEFGALNTQA..........DNSPIEVFLVDSGQRKLYKALCAQIKANK
MHS6995706.1 ...MTSEAETLILRFRDLAT.DYGETIKRHHAIC.A......QQGRVWWGWWHKAREHVPVEAFEALNERAA........ARDGGLPIYLFNAHQRRIHAARLTKIHWSP
WP_375758528.1 ....MPNVETLILRFRDLTT.PQGETVKRHNKIA.E......QHGYVWWGWWNKGGEQVPVTTFGELLTKMTNKASRRGRQSQSSLTLYLLDSGTSQLFEALCFEIKWSP
HEX7861703.1 ......MNPVLLLRFRDLAT.ALGQTIERHQEKS.R......EFGSVWWGWWSKGGEQVPQALFTKLNE..............SPFTIYLFDSFQLKLYRAKCEEIRFSP
WP_108067164.1 ....MSEIETLILRFRDLPPLENGDTVARHSEIAGK......EPGYVWWGWWNKGGEQVPFEEFRELLRKA.........R.NGGLPLYLLDSGQNQTYRAICTDISWDQ
WP_000665639.1 ......MKETYIFRFRDLGK.SEGFTIEQHNQIA.R......EEGDVWWGWWAKSGEVFPSQELRIAAE..............NLTKIYFFDSGRLKFYRAELKEVCSSA
HIR0967812.1 ....MPKLKTIILRFRDLSV...SDTIQRHNDIC.E......SLGYVWWGWWSKPQEKIPFDEFALLERKA.........HEDDGFEWFLFDSGKKCLYKALCTDIRYKT
MCH9680650.1 .MSPQVLPETLVLRFRDLAT.DPGETIDRHYDIS.N......REGRVWWGWWHKAREHVPVTAFAHINERA..........KGDGLEVYLLNAHERRVHRARLVKVHWKD

η1 β5 α3 β6 α4 β7
MisA_E coli
90 100 110 120 130 140 150 160 170
MisA_E coli .FDK.HPCPVHDM.TPPYYSD...QQYNVWFNFSSIEEVSD..........CSGLINGLAYSGAVKDFFKNN..DMFQIYSGKQISSLLELRCQDRTIWFVDKFDSGKHK
WP_316235369.1 KLTP.IATPERDA.TPNYYGD...AHYLAWFKLDLIEDTAL..........THADLQAWSYA.RVDEFFETK.KSIFDAFYDKQLTSFTELRNQDRTIWFIRPKNISDAV
MGE5343964.1 SHDP.FGTPDIEN.TPEYYKK...QEYLAWFKFTNISQ..TH........SE.KPISNSSYV.CVNELFEDG.CSKYKDFYNKKICSIEELTQQDRTIWFIRDFKKGDLS
HBB87986.1 KKAE.VESPGKPE.TPEYYSE...QKYLAWFKLTEITD..IA........DPVSVLHQFTYL.RVDEFFEDS.NSAYEPFYGKRVFSVKELRQQDRTIWFVRPFQQGDPI
MBF0556105.1 RLKE.IDPPDWES.TPLYYKE...KPCKVWYELTEIGDFIK..........DEKVLREWTYV.EVDELFETK.KSVFKDFDKKQVFSFNELRHQERTIWFLKEFESGDKT
WP_395856351.1 GGDL.VASPEPEK.TPGYYRE...KKVFAWFKLGPIEP..Y..........A.FEPSSFTYV.RVDRFFTSQ.PSRYGVFYDKRIFSTHELTEQNRTIWFIRAARSSDKL
RYZ37981.1 TGDV.GPSPELEK.TPAYYSS...KSELAWFKLGPIEP..C..........E.LKTSGFTYV.RVDSLFTSQ.PSRYSAFYGKRIFSAQELTEQNRTIWFVRAAKDTDKQ
HEX9730443.1 .REL.VPSPEPEW.TPEYYHM...TKFLAWFRLTSIGPEVPTVSIGPEARTVEKTLQGLTSV.RVDGFFRSG.ESRFGKYYGKQISSTQELIDQNRTIWFARKYDDKADR
WP_430884442.1 GKDP.VNSPNEKC.TPEYYSD...TGYMAWFKFSSIEEID...........PSEVLGKYSYI.EVKEFYKEE.ISHYEPFDSKVVISVDELRYQERTIWFVRKSIESDSK
HZX30187.1 SHNR.IRSKEPNK.TPKYYRD...KLYLSWFKIETITE..I.........NE.LELHSLSYL.LVDEFFENS.QSRYSSFYGKQVHSCAELRQQDRTIWFVREWTANDPI
HEX2079497.1 AGEP.IAAPEEGKATPGYYNQGGTARYKAWFRFSEISAQPEA........DPAAVLQSYSYE.QVDDFFEHG.ASRFRVFYGKRIASLEELRQQERTIWFVRDARPDDPQ
MBE5721025.1 .NKK.IESPEKDA.TPDYYRN...SAYHAWFKFTSITECV............ENELRNYSYV.NVDSLFSEG.EVNYTCFDNKQIYSIEELIQQERTVWFVRESKDTDSQ
MHS6995706.1 DGEP.QPSSYPEL.TPAYYRG...RRCKAWFQLCDLSPDPL..........PFSALDGLAQV.SVPDFFRGEEPPEFTRLHGVEIGGPGVLDEQNRTIWFARQLAPGEAP
WP_375758528.1 TREL.LKTPETAK.TPTYYKS...NRNLAWFKLGAIKP..S..........N.INLQTLSYV.QVDEFFVDA.PSKYTAFYNKRVHSTGELTHQNRTIWFVRPSLPTDSN
HEX7861703.1 KGDL.IPSPAPNA.TPDYYKD...QKYLAWFKLSSIEEGK............ETEITGFTNV.EVAEFFVTE..SPFKAYEGTKVTSLKDLKLLERSIYFLRNAEGRDKP
WP_108067164.1 AGDP.SLTPESDK.TPQYYRT...RKVLTWFKLSTIEP..Y..........E.LKTSDYSYV.RVDKFFTSQ.SSRYVAFYGKRIFSIQELIEQNRSIWFIRQARTSDKH
WP_000665639.1 AGDSKKKAPDNGRKTPRYYNE...DELLGWLKVSEICEIHD..........NDDVLKTLSYI.PLDSLFTTS.KDLDEQLFNKVVFSVTELKEQDRTIWKVRPAIDSDLQ
HIR0967812.1 TGER.MECPEKDK.TPSYYSD...SIYLAWFKFAQITGPLQ.......NSEALSLLRKHSYL.RVDHFFESE.RSAFTPFYNKRVYSLDELADQQRTIWFIRNFEKGDSS
MCH9680650.1 DLEP.FTSPFPWF.TPGYYRG...RRCKVWFELSKVERDEM..........AFDPLNELVQV.SVPQFFRGAEPVEFARLDGVRLGSADSLDEQNRTVWFVRRPRAGETV

β8 β9 η2 α5 β10
MisA_E coli
180 190 200 210 220 230 240 250 260
MisA_E coli THEI..ILSN.......ANVSVPSVFPKRPIELTEGRLLWLSDLHFDENK.....KYHQFDQRDQ.....KDLS....AIIKDWA...QEVEGVLISGDITWRATENEFK
WP_316235369.1 HEIH...VYD.......RSKTAPSNFPEQVIQLHSPALLWVSDPHFSDS.......NHDFSRGPG..LSRTNLSEAIRRDLEHMG.K.QSIGGLLISGDLTWKSAREEYE
MGE5343964.1 HEIK...LLD.......HHKIKPADFPEEYFQTSSRHLLWLSDLHFSNSN.....ECYGFPITSS.DEVKERLEQRIEHALKENN.I.KNIGGAIISGDITWKAAKEEFN
HBB87986.1 QEVS...LLD.......SRKLAPLHFATEYFESKSAALLWVSDTHFSD........RHHAFPPKPG.P.NDYPLADRIKTNFK....D.KVVAGLIMSGDITWQALPAEYD
MBF0556105.1 HEIL...LYD.......TSRVNPANFPEKIIESDSSTLLWLSDIHFSED.......SNHAFPYEKG.AQSGYNLFETIQKDLQSQE.L.NKIGGIIITGDLTWKASKKEFE
WP_395856351.1 HEVS...LLD.......AATLTPEHFPRRFIQTGSNNLLWVSDLHYTSGPN....NHHGFSLDPK.TPARRTLGQAVQDALEKQQ.I.KDVGGVLVTGDITWRAAEEEFQ
RYZ37981.1 HEVS...LLD.......AATLSPEHFPERFIQSGGSDLLWVSDLHYGSPPH....ATHGFPLDPK.TPGKRTLGQAVQEALESHG.V.KEVGGVLVSGDISWKAAPREFE
HEX9730443.1 EHSSTPPSAD.......TTAPYQEPFPPTYVSSYKHTLLWLSDLHF.........GHHAFPESGD.T.LERNLALALEEDLKRIH.K.EELAGVLITGDLTWGGEKKEFD
WP_430884442.1 TEIV...LYT.......PYSSKSEDFIPHTIDAENSRFLWLSDLHFNSTADEQVKSN.........DLSSVDFSDALDKYVDGNN...KPIGSVLISGDFTTKAAPEEFD
HZX30187.1 HEVR...LLD.......GKSISPVTYESEFANTRSLNLLWVSDLHFSD.......HHHNFPSTTS.TAARQDLGQAIETSAAKHK.I.FDFAGILVSGDITWKAEASEFD
HEX2079497.1 QEIR...LLD.......SHRISPGHFPEQFQQSASLNLLWLSDVHYSLD......GHHAFPAAPD.A.YAKPLADRIEHACQEFG.V.RDLGGIILSGDLSWRAAPEEFA
MBE5721025.1 NEIV...LLN.......SDYVQPNNFSKKYFQSHGSSLLWLSDLHLADS.........DFSVDND..ETTKSLFEHIQGCLSNAQ...DEIGGLIITGDITSTAEKNGFE
MHS6995706.1 KSLDAVVGARR.EVSRPVG..AEANFPREFFQTRGRRLLWLSDLHFAKGAH...REHHGFAYQHDEKAYRYNLHHEIERVLDHHE.VLLDVEGLLVSGDLTWKSDVEEFR
WP_375758528.1 HEIS...IAG.......TEQLAPSHFSRNFTSSSSLNLLWVSDLHYTAGSN....SHHAFPIKPS.T.AKKSLGHAIELALRDSG.T.PDLAGVVVSGDVTWKADPAEFE
HEX7861703.1 LDEV...LKT.......PLSQPAEPFVQDFKVSPHHALLWISDLHFGE........NHGFPTGEE..VTKRQLWDALYSACREHN...IQPAGIIASGDFTWAGTSAPFK
WP_108067164.1 HEIS...LLD.......AQSVSPEHFQRTFIQSDSRNLLWVSDLHYTFPTNKNEKTHHAFAVDRN.APARKRLGEALEAALKDHK.I.EDLGGMLVSGDITWKAIPEEFE
WP_000665639.1 HELL.............ASHYIPYNFNQKYSQKKGEFIIWLSDIHFDNGK.....GKHAFPAQDN..DQQKCLSSRVVELADKYS.NGNKCAGLAISGDLTWQSQVEGFE
HIR0967812.1 HEIHS...FS.......SSLNDDKNVDQEFRILPTQDVLWISDLHFSN.......RHHAFGILPG...SDNRLQTRLHKELSELNQKEHTLSHIIISGDLTFEASKEEYA
MCH9680650.1 RSMDEFIGTGSRRRTGPVGAHEDQSFPRDYFLTRGRRLLWLSDLHFAKGEH...RHAHGFAYQGEDTAYQFNLHQEIERVLEDHK.VLLDVEGVLLSGDVTWKADPEEFR

α6 β11 η3 α7 α8 α9 β12
MisA_E coli
270 280 290 300 310 320 330 340 350 360
MisA_E coli QAEEFIENLC.SS....KRVNIDGIGMCPGNHDVSFSEGYSADVKKALVKYHEMQHGNGNLSSDEWELLIAVDVLPEFKRNYEQFFRNIVSTDANQYLSMGKRFLIMNQK
WP_316235369.1 QAAQFIADVK.SW....AKLTSSEVLVCPGNHDLAFSSEPWEKGT......................PAIE..TSEQAAFEYKRFYEELYEVKPNAYLSSGRRFLVPNGG
MGE5343964.1 LAHSFILNLF.SW....SKLNSYQLAMCPGNHDIAFSDNPSDGDS......................KIIR..AFPDAREEFETFYEQLFYVKPNEFISSGRRFLLGNAI
HBB87986.1 TAKEFIRSLT.YW....SFLKSDQIVVCPGNHDLSFSEDPADKDK......................PIEV..VGDGFKKAYSTFYQDTFNIGPNEFLSSGKRFLMGRAV
MBF0556105.1 RVHNFLQDIM.SC....YSLSPNQIILCPGNHDIAFSDEPWSKNT......................PVPE..YTEESEKNYSEFYKGLFSVTPNEYLSSGRRLLLEKTF
WP_395856351.1 QSLAFFKWME.ST....ANLTRFQFAVCPGNHDLAYSSRDEAHDA......................PVDV..AYPEARKQYAKFYTSLFGLSPNEHLSCGRRFLLDDCH
RYZ37981.1 EALAFFRWME.SS....ARVTRFQFAVCPGNHDLAYSTGEEGADA......................KIDF..TFADARAAYSDFYARLFDLPPNEYLSCGRRFLLAGSF
HEX9730443.1 QALEFIRKVH.SW....STLELHQFLCCPGNHDLRFSDKPMDKDR......................PVQT..ALAEARAAYSLFYEDLYRHKPNDYLSCGRRFLLGNHL
WP_430884442.1 ASRKFIDRIK.VK....NSLKYEHFAFCPGNHDFKFIPKGEDGKLE.....................QFERREVDPENTENYRAFYEEVFGKEPNKFFALGRRYLVQNTI
HZX30187.1 KAKNFLSRIASSP....SRLDNYRIAIIPGNHDIKLSDEPENKEA......................KVNEEIAPAIARAEYSKFYRDLFYCSPNDYLSCGRKFLLGGSI
HEX2079497.1 HALHLIRRLQ.TW....SRLDNYQVAVCPGNHDIPFSTAPWEKGG......................TVER..SPADATREYARFYSELFYLAPNEFLSCGRKFLLGGAV
MBE5721025.1 KATKLIDDLS.RN....YVFTNENIAICPGNHDFKFSPKDLDVDE......................KPKA..VAKRYTKAYSNFYKSVYNISPNEYYCCGKKILLSSGH
MHS6995706.1 EAGIFLRELVELTGRPGAEEQAARIAMCPGNHDLRFSPEPWRKDA......................PITA..VEGTARRGYEQLYRDLFGISPNEYLCMGRRFLLGGAI
WP_375758528.1 QSKSFFDWTR.SW....AKLEPHQFAVCPGNHDVAFSARPNDKDS......................PIDI..AFEQARNPYSKFYQDLFHLPANQFLSCGRRILVGGAI
HEX7861703.1 DAATFLSKLT.SV....LGLQERDVLIVPGNHDIARTTATG...........................IGL..VSKAESEGYRSFYKEFYKNEPNEFLSVGRRFVLGNTH
WP_108067164.1 QSLSLFHWAQ.KW....ASLTSYHFSICPGNHDLAFTQRTEAKDA......................PIER..TFDMAKEAYAAFYARLFNLRPNSHLSSGHRYLLGASH
WP_000665639.1 LASKFIKDVS.SS....LSLTPDDIIICPGNHDVGLVSKEQYFEI...........MGKPTTDTPWATL.AENYHKGSKENYIKFYKDVFQRKPEEDLSQGRKFLLGGHK
HIR0967812.1 SALEFVNFMR.ST....YNLNDNCYSICPGNHDLKFSEKPYAEDD......................KVTI..AYDSSKEAYIDFYRQVFGADPTESLYSIRRFLTPDLV
MCH9680650.1 EARTFIRELIAKT...GKTDQAARVALCPGNHDIRFSDEPWRKGA......................PIDV..ASDEARAAYGAFYETLFDTEPNRHLSMGRRFLLAGAV

β13 α10 Interface loop 2 β14 Interface loop 1 α11 β15
MisA_E coli
370 380 390 400 410 420 430 440 450 460
MisA_E coli IVDVCFLNSNSLQQHKLAFQGQGYVGVKQRDDAAKEMGWKRNKK.........ITGGYRVVVLHHNLYPVNYAETPY..IGVASGLVYDTEAILKWCFENGVDLILHGHT
WP_316235369.1 LVDVASLNSNVLQQFAGAFQGQGFLGMPQLDDTASALRWSMDRS.........RAKAFRLCMLHHHVVPILHREHPH..LGVAASVVHDAGALMRWLVENEVDLVLHGHM
MGE5343964.1 PVEIVCLNSSFLEQKRNEFQGHGFLGKQQLDNAARQMGWENNP..........DPIAFRIVVLHHHLLPVTFREEPV..FNYQYSVVLDAEAFSQWLIKHGVRLVLHGHK
HBB87986.1 PVDIVCLNSSSLQQLKSAFQGHGFIGDRQMDDAAEQMKWETNP.........EKPRAYRIVVLHHHVLPTTYSATPE..PNYPYSVVLDAEALSRWITRHRVDLVLHGHM
MBF0556105.1 LVDVCSLNSSYLRQTKDVFQGHGYVGNKQQDFVAKEMRWNDDER........KSIFPFRIVLLHHHVVPVIPQELAV..YEQQSSVVYDAGALCNWIVKKHVNLVLHGHM
WP_395856351.1 PVEVVCLNSSVLQQRAGVFRGHGFVGEDQLKDAANAFGWSSEST........AGGRPFRIVMLHHHLVPVNYREQPD..PTISYSVTLDAEALMRWVVQYRVDLVLHGHM
RYZ37981.1 PIEIVCLNSSLLQQRPGVFRGHGFVGEDQLRDAAKEFGWSGRDV........QRGRPFRIVMLHHHLVPVTYRESID..PKVSYSVTLDAEALMRWVVEHRVDLVLHGHM
HEX9730443.1 PVEVVCLNTSFLQQKKKIFQGHGLVGRDQLKDAANRQGWRLRRDRHEEPAARPFPRAFRILVFHHHLIPVIFREDPY..PEHRTSVVFDAEAIVRWIVDHEVDLVLHGHM
WP_430884442.1 PVEVVALNSHVLQQFDGQFR.SGYISSEQLQLVENRMGWTNKE..........KLKPFRIAVLHYNLIPVDYNLEHT..IEEGVNVLIDSEQFIRWLLKNDINLVLHGHT
HZX30187.1 PVEVACLNSSLIEQKKDWYQGHGFVGEEQLNDVASGMGWSLP.A........PENRPIRIVMLHHHLMPVHYRTTPF..GGKAYSVVFDSEAIVQWIVSHRVDLVLHGHM
HEX2079497.1 PVELVCLNSSLLWQKKGVFQGHGFVGEDQLQDAARKMGWTERT.........SEPLPLRIVVVHHHLMPVTFREQPV..AERSYSAVLDAEALTRWLLQHHVQVVLHGHM
MBE5721025.1 VVEIVALNSIYLQQHQ.NFNGHGYLSEKQLNFVETEMGWNNKK..........ARNVIRIVMMHHHYLPVCYTEAID..VKRASSVVYDADRLMNWMIKHDVKVLLHGHK
MHS6995706.1 PVEVVCLNSSLLQQTPQVFQGHGFIGEGQLRHAARAAGWSRGEN.......SDAPRAIRIVVVHHHLLPVIHQLDPS..GTASYSTPLDAERLANWVVEHRVDLVLHGHM
WP_375758528.1 PIEIVCLNSSLLEQRPGIFQGHGFVGDEQLRDASKQLGWEGKSD........EAPRPYRIVVLHHHLVPTSFREQPV..PGALYSVVLDAEALMQWMVKHRVNLVLHGHM
HEX7861703.1 AVEIVGLNSVSLSQMK.DFSGFGYVGQKQMGKAVEAYGWDKDVA........GRNHPVRIVVMHHHLLPVNLVETPG..PNPNYSMTLDAEAVTQWAIENRVSVVLHGHM
WP_108067164.1 PVEIVCLNSSWLEQRKGFFQGHGFVGDEQLREAAESFGWNKKGD........DEGRPYRIVMLHHHLVPVTYRAQPA..PSAAYSVILDAEALMEWVVQYRVDLVLHGHM
WP_000665639.1 VVEVAALNSCVLQQVKDSFLGMGFIGEKQLSNVAESMGWMNKSG....EYISKKRGVTRIAMLHHHLTSINEAEDAY..LDSKYSVTLDAERLLRWVVKHKVDYILHGHM
HIR0967812.1 PIEVIAINSCLLQQDKDHFRGMGYVGNDQRNEIEGKLALTN............GKKVFRILVMHHHLMPVMFSEEPK..VSEMYSLTLDSEAISQFVLRNNINVVLHGHA
MCH9680650.1 PVEIVCLNSNVLQQEQSVFQGHGFIGEDQLRHAAKEAGWDDTRD....TSYRDRPRAVRIAVVHHHLLPVIHQLLPERGGGHSYSTPLDAERLASWIVEHRIDLVLHGHM

β16 β17 η4 β18 β19 β20
MisA_E coli
470 480 490 500 510 520 530
MisA_E coli HERCVTKVSRKVDNHD........KSVWIVSLGSTGVIQGHLV...GCNEFAELDFKGDRIKVIFYNIKHNTIEH.NGEII....LD.............
WP_316235369.1 HSPALVKERRALDYP....KQENWHEITIAALGSSGVNASHRP.N.VPNSYGLIEFLRDGARLTVRNISSDDAIHHDQRMVYSAIVPYRQ.....V....
MGE5343964.1 HDPFLIKISKPRITNH...QVKGWGDYHVLGMGSSGASQKHLGDI.GFNTIGVLEFKKNKIEISLIKIHPVNDS....FKEWSVEIPYNE.....HRDFK
HBB87986.1 HQPFCARISRPIDVNN...PEQSWHEFNVIGMGSSGVKG.ELGEI.NQNTVGFLDFAHDELSVSIHSVHPVNPS....KEIWTVKLKYHP..........
MBF0556105.1 HHTKILREKRSLLLKK...DNVKWHEFTIASLGSTGVASSHNQLD.NANVYGIVKFTDKDINLTVRKIYSKEPDTSTDSTSVDLKIPYEE.....YE...
WP_395856351.1 HQPSCVRLSKPLELKG...EVRGWHDFYVVGMGSTGVARDHHGAI.GKNTFGVLSFDPQGVKVTVYGVYPTDPA....EKIWSVHIPFLH.....H....
RYZ37981.1 HQPACVRISKPLKLKE...EIDGWHDFHVIGMGSTGVESGHQGAI.GRNTFGILHFDAQGVRVSVYTVSPSDPS....EKLWSVQIPFAR.....P....
HEX9730443.1 HEPFIARIARPVPDSP....GKPWHEFHVMGLGSSGVAQDHLGDQERHNTYGLLEFGPESLQLSIRRIHPKSLPA.DQEQRSSIEIRYTH.....LAKS.
WP_430884442.1 HQFFHTKIGRSETLDN.....VDYKEVSIVGMGRTGNEASVKDAS.SKNNFAILEFEQDKLIVEFIEVNKTDTPN....GKHRISIDY............
HZX30187.1 HEDFCARISRPIDGKP..SNEKGWHTFHLLGMGSTGVVGED..KN.GPNTYGVLRFTKHGVNVSVFTVDESQPS....ELVWTVDIPRSQ..........
HEX2079497.1 HSPFHTTVERPLQFGP.....GPRHRLHVFGMGSSGVGVGDLGEV.KQNLFGVMKLSREALTMTYYSVDPTNPP....GRLAELQVRLRQ.....AAD..
MBE5721025.1 HKSIVAQVTYPDTSFSNENNETQMKKISVIGMGGTGCKH.......TQNLFGTLGFDDNKLYIKFYQIYSDESFE..DSEYQTIVLPLER..........
MHS6995706.1 HEPFCVELHRGATIES...PRSAWHHFTVVGLGSTGVSLEHRSSG.TPNLAATLLFNSRSIEIEMFEILPSGPVR...ARHAHFEIPIRR.....GD...
WP_375758528.1 HQPSCTEIVKPTSLVG...SVSNWWRFHVIGMGSTGVERNHLPPN.TPNTFGVLQFKRNSVRVTVRSVDAVAES....QEVWNIELPYES.....ARERA
HEX7861703.1 HTVWNARIHRPKRNGI..DDLGTAPALNVCALGSTGVAKTFHGSP.PYNTFGAISCVDGTMRLKIFSIQDYAKS....ELLLTIDMPVVRAPYEEAAHH.
WP_108067164.1 HQPSYIKLSKPTQLKG...RLTGLHEFHVLGMGSTGVVREDVGAV.GKNTFGVLRFGASGVTVTFYSISDTDPS....EEIWSVLLPYPQ.....TRGT.
WP_000665639.1 HRSSCITIKKILSPLEPVSASNPEHTFQIISLGSSGVASSELPNQDCANYACIMDFSGEKLAFKFFKLDRQNGAN....ETATYAIEGLS..........
HIR0967812.1 HKEFYSEIVRISK.......EGSRKKYHIIGIGSAGATATDLSDG.RKNMFGLLSFSKDSLCVTEYTLNANGESS...REIASYTIPYFE.....TCDF.
MCH9680650.1 HEPFCVEINRGTTIES...PREDWHTFTVCGLGSTGVAREFRLSG.TPNLAATLEFNSKSVKIEMYEIVASGPVR...RKHAEFEVPIRR.....RV...

**Extended Data Fig. 4 | Sequence alignment of MisA from various species.** Sequences of MisA homologs from different species were aligned using Clustal Omega and visualized with ESPrip[38,39]. MisA residues that contact $m^6dAMP$ and $NAD^+$ are indicated with magenta squares and purple pentagons. Residues in MisA that coordinate the metal ions are indicated with slate triangles.

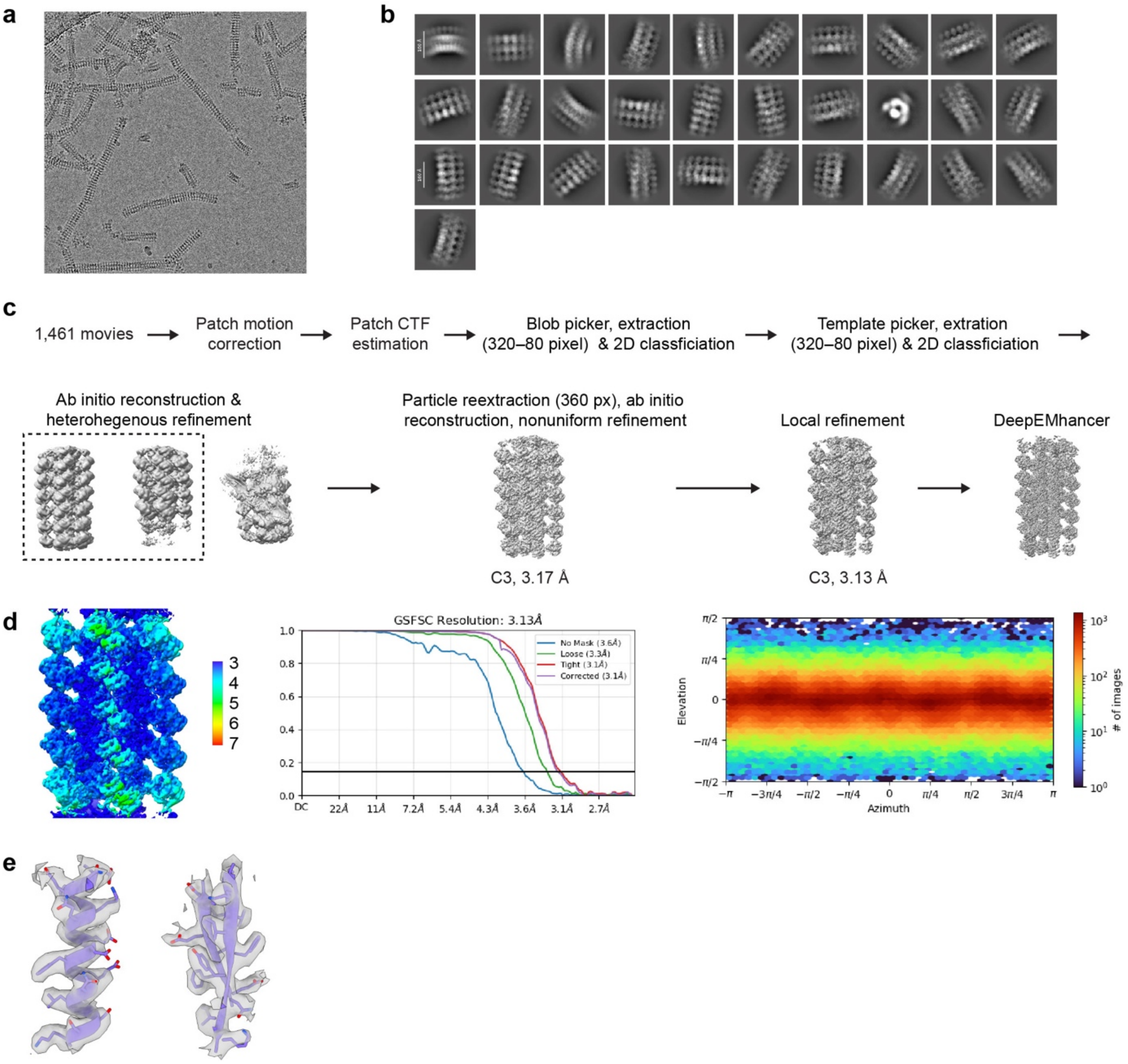

**Extended Data Fig. 5 | Cryo-EM data processing of $m^6$dAMP-bound MisA filament.** **a**, Motion-corrected cryo-EM micrograph of $m^6$dAMP-bound MisA filament. **b**, Selected 2D class averages for 3D reconstruction of $m^6$dAMP-bound MisA filament. **c**, Workflow of cryo-EM data processing for $m^6$dAMP-bound MisA filament. **d**, Local resolution map, FSC curves, and particle distribution for the map of $m^6$dAMP-bound MisA filament. **e**, Sample cryo-EM densities and corresponding models of $m^6$dAMP-bound MisA filament.

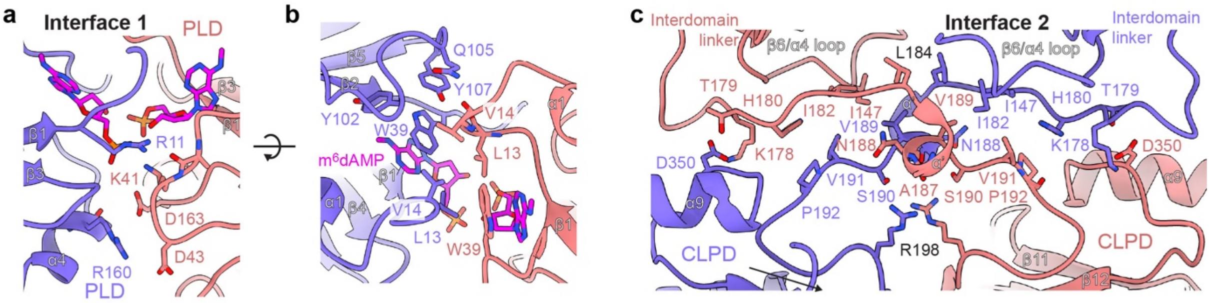

**Extended Data Fig. 6 | Structural analysis of $m^6$dAMP-bound MisA filament. a,b**, Close-up view of MisA_A/B dimerization interface 1 in the filament. Two $m^6$dAMP molecules are occupied in proximity in MisA_A and MisA_B. **c**, Close-up view of MisA_A/B dimerization interface 2 in the filament. The interdomain linkers of MisA_A and MisA_B dimerize and bridge the PLDs and CLPDs.

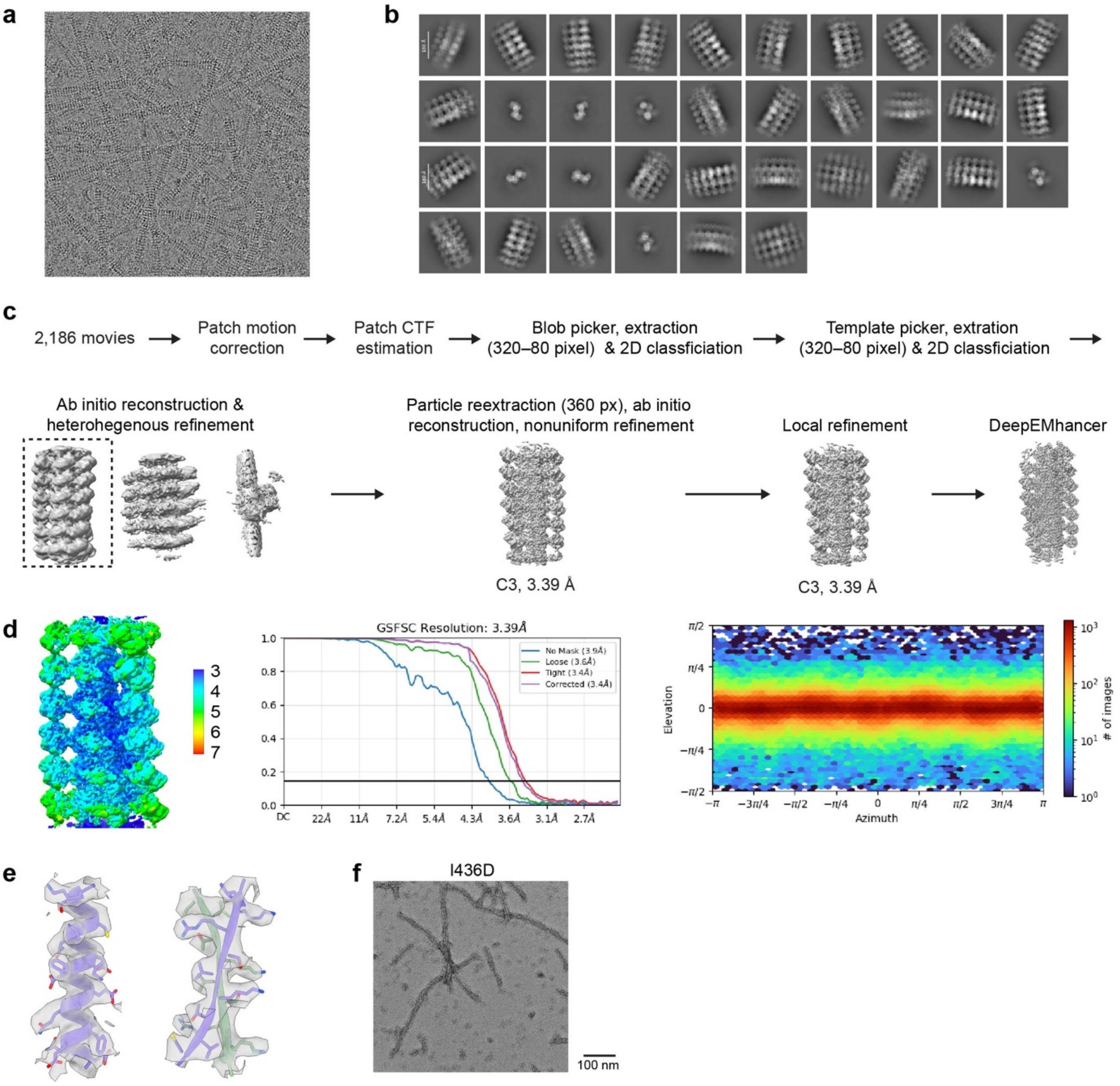

**Extended Data Fig. 7 | Cryo-EM data processing of $m^6dAMP$- and $NAD^+$-bound MisA N288A filament.** **a**, Motion-corrected cryo-EM micrograph of $m^6dAMP$- and $NAD^+$-bound MisA filament. **b**, Selected 2D class averages for 3D reconstruction of $m^6dAMP$- and $NAD^+$-bound MisA filament. **c**, Workflow of cryo-EM data processing for $m^6dAMP$- and $NAD^+$-bound MisA filament. **d**, Local resolution map, FSC curves, and particle distribution for the map of $m^6dAMP$- and $NAD^+$-bound MisA filament. **e**, Sample cryo-EM densities and corresponding models of $m^6dAMP$- and $NAD^+$-bound MisA filament. **f**, Negative stain EM micrograph of the MisA I436D mutant, showing that it forms extensive filament structures under experimental conditions.

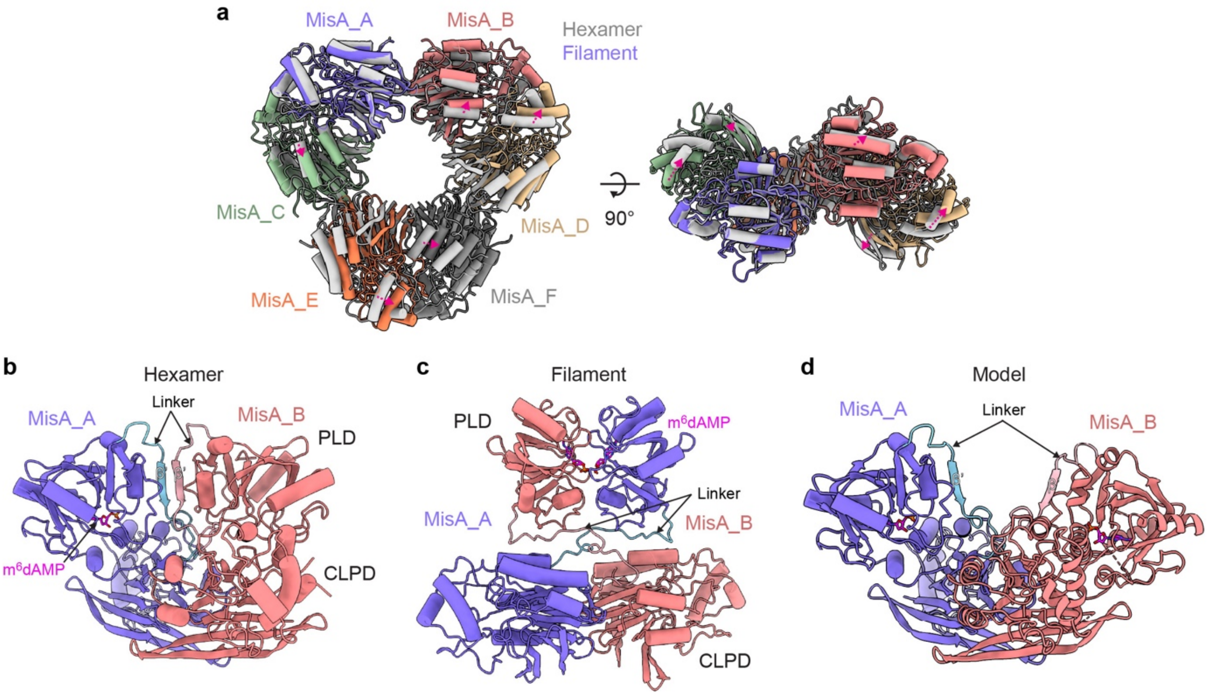

**Extended Data Fig. 8 | Conformational change of MisA upon filament formation.** **a**, Structural superimposition of MisA hexamer and the hexamer unit of the filament in two views. Only CLPDs are shown. MisA hexamer is colored gray, while individual protomers of the MisA hexamer unit in the filament are colored separately. The pink arrows indicate the relative motions of MisA CLPDs when it transitions from hexameric to filamentous state. **b,c,** Dimer assembly of MisA_A and MisA_B in hexamer (**b**) and filament (**c**). MisA_A and MisA_B are colored slate blue and salmon, while their interdomain linkers are colored sky blue and light pink, respectively. **d**, A model of $m^6dAMP$-bound MisA dimer was generated through superimposition of a copy of MisA_A to MisA_B in $m^6dAMP$-bound MisA hexamer. The $\beta$’ strands of two MisA protomers separate upon $m^6dAMP$ binding.

### Extended Data Table 1 | Cryo-EM data collection, refinement and validation statistics

| | **MisA dimer** | **MisA hexamer** | **MisA hexamer–$m^6$dAMP** | **MisA filament–$m^6$dAMP** | **MisA (N288A) filament–$m^6$dAMP–$NAD^+$** |
| --- | --- | --- | --- | --- | --- |
| EMDB | EMD-81968 | EMD-81971 | EMD-82000 | EMD-81977 | EMD-81979 |
| wwPDB | | 43LV | 43MV | 43LY | 43MA |
| **Data collection and processing** | | | | | |
| Magnification | | 120,000× | | 120,000× | 120,000× |
| Voltage (kV) | | 200 | | 200 | 200 |
| Electron exposure ($e–/Å^2$) | | 50 | | 50 | 50 |
| Defocus range (μm) | | 1.4–2.0 | | 1.4–2.0 | 1.4–2.0 |
| Pixel size (Å) | | 1.2 | | 1.2 | 1.2 |
| Symmetry imposed | C2 | D3 | C1 | C3 | C3 |
| Final particle images (no.) | 117,829 | 313,722 | 174,906 | 575,535 | 295,504 |
| Map resolution (Å) | 3.88 | 3.29 | 3.58 | 3.13 | 3.40 |
| FSC threshold | 0.143 | 0.143 | 0.143 | 0.143 | 0.143 |
| **Refinement** | | | | | |
| Initial model used | | AF model | AF model | AF model | AF model |
| Model resolution (Å) | | 3.2 / 3.5 | 3.6 / 3.8 | 3.0 / 3.3 | 3.3 /3.6 |
| FSC threshold | | 0.143 / 0.5 | 0.143 / 0.5 | 0.143 / 0.5 | 0.143 / 0.5 |
| Model resolution (Å) | | 3.6 | 3.7 | 3.4 | 3.7 |
| Map sharpening *B* factor ($Å^2$) | | -157 | -134 | -100 | -90 |
| Model composition | | | | | |
| Non-hydrogen atoms | | 15,822 | 18,772 | 131,340 | 132,510 |
| Protein residues | | 1,956 | 2,315 | 16,110 | 16,110 |
| Ligands | | 0 | 1 | 90 | 90 |
| *B* factors ($Å^2$) | | | | | |
| Protein | | 81.91 | 82.45 | 92.22 | 101.48 |
| Ligand | | NA | 83.11 | 71.51 | 99.39 |
| R.m.s. deviations | | | | | |
| Bond lengths (Å) | | 0.009 | 0.010 | 0.004 | 0.006 |
| Bond angles (°) | | 1.539 | 1.538 | 0.829 | 1.093 |
| Validation | | | | | |
| MolProbity score | | 2.20 | 2.25 | 1.78 | 1.96 |
| Clashscore | | 10.99 | 12.85 | 7.47 | 9.30 |
| Poor rotamers (%) | | 0.06 | 0.1 | 0.08 | 0.01 |
| Ramachandran plot | | | | | |
| Favored (%) | | 85.89 | 86.57 | 94.68 | 92.62 |
| Allowed (%) | | 13.65 | 12.59 | 5.03 | 7.10 |
| Disallowed (%) | | 0.47 | 0.83 | 0.29 | 0.28 |
